# Cholesterol deficiency in *C. elegans* activates MAPK^mt^ signaling to preserve mitochondrial homeostasis

**DOI:** 10.64898/2026.12.08.772240

**Authors:** Or Ben Hamo, Benjamin Trabelcy, Raj Rani, Hiba Zaidan, Maya Lazlar, Ifat Abramovich, Bella Agranovich, Lilach Simchi, Boris Shklyar, Ratni Saini, Hans-Joachim Knölker, Yoram Gerchman, Amir Sapir

## Abstract

Cholesterol deficiency (CD) elicits broad physiological responses, yet the mechanisms underlying these responses remain poorly understood. By combining transcriptomic and genetic analyses in *C. elegans*, we found that CD activates the protective mitochondrial p38 MAPK stress pathway, MAPK^mt,^ and identified KLF-2 as a previously unrecognized downstream transcription factor in this pathway. A targeted chemical screen revealed that the C4-methyl sterol branch of cholesterol metabolism regulates MAPK^mt^ activation independently of steroid hormone function. Lipidomic profiling of CD animals showed increased cardiolipin, suggesting inner mitochondrial membrane remodeling, while metabolomic profiling identified a TCA-cycle signature consistent with a bottleneck at the succinate-to-fumarate step. HIF-1 target gene induction and increased sensitivity of *hif-1* mutants to cholesterol deficiency suggest that succinate accumulation activates a protective HIF-1 response. Together, these findings define a mitochondrial stress-response mechanism linking cholesterol availability to mitochondrial homeostasis, as reflected in the metabolic and energetic state of animals.

## INTRODUCTION

With only limited occurrence among bacteria^1^, steroids are a defining biochemical signature of eukaryotes, with cholesterol being the predominant sterol in animals. From its identification in gallstones in the mid-18th century, through Konrad Bloch’s elucidation of key steps of its biosynthesis^2^, to Goldstein and Brown’s discoveries of the primary regulatory mechanism of its homeostasis^3^, cholesterol has emerged as a central component of cellular membrane structures, steroid hormone signaling, and metabolism^4^. Because cholesterol and its derivatives support membrane organization, signaling, and metabolism, disruption of cholesterol homeostasis can affect multiple biological processes^5^. Dysregulated cholesterol metabolism is a causal factor in cardiovascular diseases, including atherosclerosis and stroke^6,7^, which, according to the World Health Organization, are the leading causes of death worldwide. In addition, impaired cholesterol metabolism has been implicated in neurodegenerative disorders such as Alzheimer’s disease^8^. These conditions illustrate the broad spectrum of human diseases affected by altered cholesterol metabolism.

Cholesterol composition and abundance vary markedly among tissues, cells, and subcellular compartments. For example, the plasma membrane contains approximately 40-fold more cholesterol than the endoplasmic reticulum (ER) and mitochondria^8^. Dedicated protein carriers and transporters maintain subcellular distribution^10^ by acting in specific subcellular domains such as the mitochondria-associated ER membranes (MAMs), which facilitate cholesterol delivery to mitochondria^11^. A growing body of evidence suggests that cholesterol has structural and metabolic functions within mitochondria. Although the inner mitochondrial membrane (IMM) probably lacks cholesterol-rich lipid rafts^9^, cholesterol may form nanodomains at highly curved regions of the IMM suggested to serve as platforms for mitochondrial DNA (mtDNA) replication^12^. Mitochondrial cholesterol (mCol) also participates in contacts between the outer mitochondrial membrane, the ER, and lysosomes. Dysregulated mCol may therefore alter crista architecture, oxidative phosphorylation, mtDNA maintenance, and the interaction of mitochondria with other organelles^13^. Cholesterol enrichment has been shown to impair mitochondrial clearance in Alzheimer’s disease models^14^. A second major aspect of mitochondria-sterol crosstalk is the biosynthesis of steroid hormones. Cholesterol is transferred to the IMM, where CYP11A1 converts it to pregnenolone, the precursor of glucocorticoids, mineralocorticoids, and sex steroids^15^. Mitochondrial dysfunction can therefore impair steroidogenesis, further demonstrating the interdependence of mitochondrial homeostasis and sterol metabolism. This relationship extends to oxysterols, which participate in cholesterol metabolism and signaling and have emerging roles in brain physiology and disease^16^. Some oxysterols are synthesized by enzymes located in the IMM, whereas others are made through nonenzymatic cholesterol oxidation driven by mitochondrial reactive oxygen species^17^. However, the cellular response and functional consequences of impaired mCol metabolism remain poorly understood.

Vertebrate studies of cholesterol–mitochondria interactions are complicated by tissue complexity and homeostatic feedback. In particular, compensatory upregulation of HMG-CoA reductase following cholesterol depletion^3^ limits the extent to which dietary or pharmacological depletion can be used to investigate the biological functions of cholesterol and its derivatives. Consequently, despite growing evidence for cholesterol–mitochondria interactions, their regulation and physiological significance remain incompletely understood. The sterol-auxotrophic nematode *Caenorhabditis elegans* (*C. elegans*) provides a powerful system for overcoming these limitations, as its sterol composition can be precisely controlled through dietary supplementation^18^. Dietary and genetic studies have defined two major functional branches of cholesterol metabolism in *C. elegans*. The first branch converts cholesterol into dafachronic acids (DAs), steroid hormones that activate the nuclear receptor DAF-12 under favorable conditions and promote reproductive development. When cholesterol is scarce, reduced DA signaling instead directs larvae into the dauer diapause state^15^. Cholesterol is also metabolized to C4-methyl sterols such as lophenol that contribute to molting and cuticle integrity^20,21^ through mechanisms that remain poorly understood. Cholesterol-depleted animals can be fully rescued by the co-supplementation of dafachronic acid and lophenol, demonstrating that these two metabolites constitute the principal sterol derivatives required for *C. elegans* physiology^22^. Dafachronic acid synthesis is thought to occur outside mitochondria^23^, which, in contrast to mammalian systems, enables a focus on the non-steroid-hormone roles of *C. elegans* mitochondrial steroids.

## RESULTS

### Cholesterol depletion triggers innate immunity and mitochondrial surveillance axes

To unveil the different roles of cholesterol and its byproducts in animals, we used *C. elegans* as a discovery platform. Through dietary manipulation, we examined the effect of dietary cholesterol depletion, repletion, and ten-fold supplementation on *C. elegans*. Animals grown in the absence of cholesterol completed development to reproductive adulthood during the first generation, whereas developmental arrest became apparent only in the second generation^20^. This enabled us to characterize cholesterol deficiency responses in reproductive adults and to distinguish early molecular responses to cholesterol deficiency from secondary consequences of developmental defects. GC–MS quantification showed that cholesterol levels in *C. elegans* closely tracked dietary cholesterol availability (Figs. 1A, B and S1A), confirming that dietary manipulation effectively controls cholesterol content in this organism. We next examined whether altered cholesterol levels in *C. elegans* trigger cellular stress responses. To this end, we screened fourteen established reporters for diverse stress pathways, including the different branches of the unfolded protein response (UPR) as well as several alternative, less-characterized stress responses (Fig. S1B). Under conditions of cholesterol deficiency, only two reporters were consistently induced (Figs. 1C, D and S1B). The first, *tbb-6p::gfp*, is a marker of the mitochondrial surveillance pathway (MAPK^mt^) that signals through the DLK-1–SEK-3–PMK-3 cascade^24,25^. Despite activation of this mitochondrial-related pathway, the canonical mitochondrial Unfolded Protein Response (UPR^mt^) reporter *hsp-6p::gfp*^26^ was downregulated in cholesterol deficiency (Fig. 1C, D), suggesting that cholesterol deficiency selectively activates MAPK^mt^ among the mitochondrial surveillance pathways. The second reporter, *sysm-1p::gfp*, is regulated by the distinct SEK-1–PMK-1 innate immunity pathway^27^ that was also linked to mitochondrial homeostasis^28^. Interestingly, these two reporters are regulated by two distinct p38 MAPK signaling cascades.

**Figure 1.**
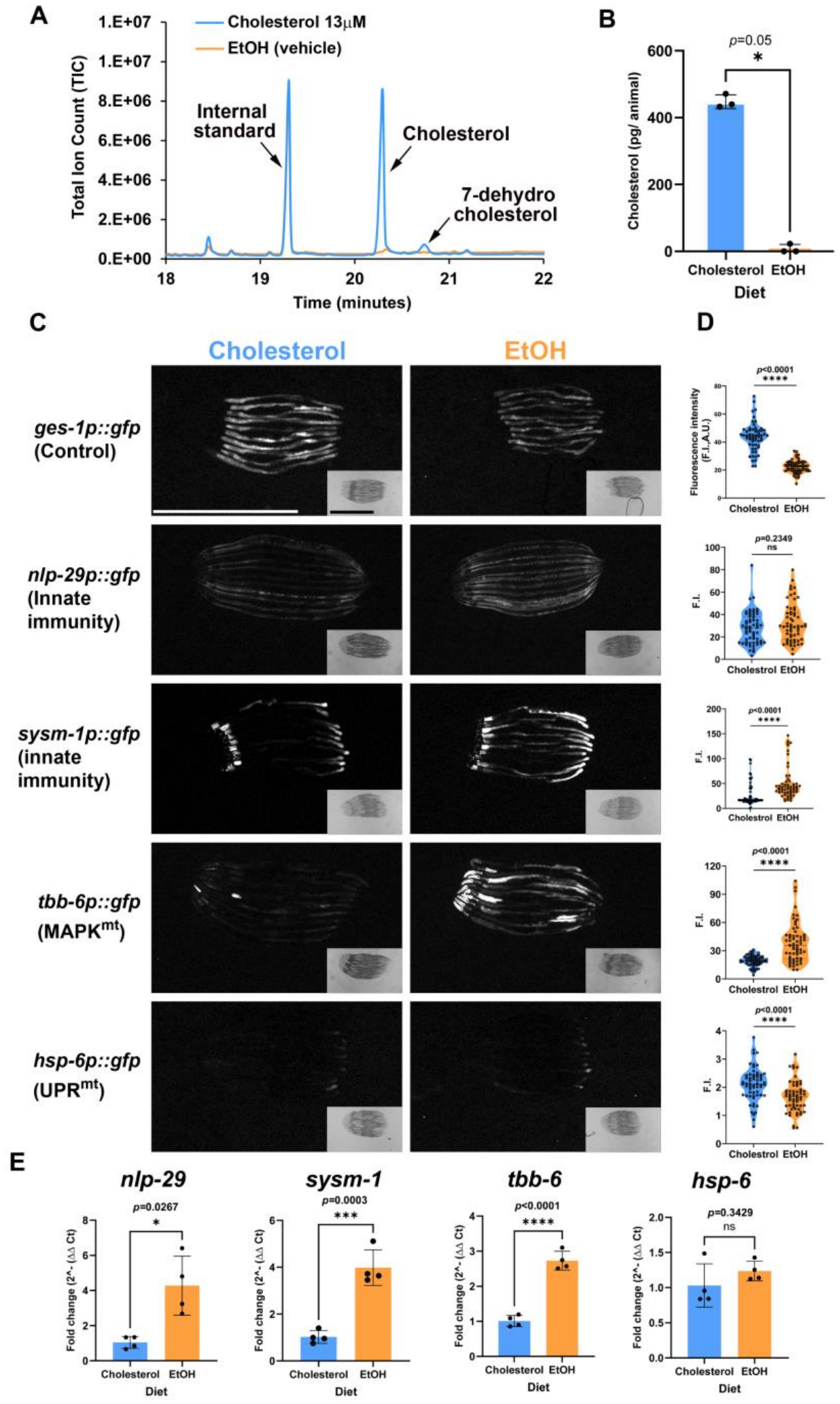
Cholesterol depletion selectively activates a mitochondrial stress-response reporter in *C. elegans*. **A.** Representative GC–MS chromatograms of sterols extracted from animals grown on cholesterol-supplemented (13 µM) or cholesterol-depleted (EtOH vehicle) diets. Peaks corresponding to the internal standard campesterol, cholesterol, and 7-dehydrocholesterol are indicated. **B.** Cholesterol content per animal under cholesterol-supplemented or cholesterol-depleted conditions; n = 3 biological replicates; Welch’s *t*-test. Here and throughout, error bars represent the standard error of the mean (SEM), normality was assessed using the Shapiro–Wilk test, and equality of variances using the F-test. All subsequent two-group comparisons were unpaired and two-tailed. **C.** Representative fluorescence images of stress-related reporters in animals grown under cholesterol-supplemented or cholesterol-depleted conditions. Insets show corresponding bright-field images. Scale bars, 1 mm. **D.** Quantification of fluorescence intensity in the animals shown in **C.** Each point represents one animal. Mann–Whitney tests were used for *nlp-29p::gfp*, *sysm-1p::gfp* and *tbb-6p::gfp*; Student’s *t*-test was used for *ges-1p::gfp*; and Welch’s *t*-test was used for *hsp-6p::gfp*. **E.** Relative expression of screen candidates measured by RT-qPCR; n = 4 biological replicates. Student’s *t*-tests were used for *tbb-6* and *sysm-1*, Welch’s *t*-test was used for *nlp-29*, and the Mann–Whitney test was used for *hsp-6*. ns, not significant.

Importantly, although excess cholesterol contributes to numerous human diseases^6,7^, and *C. elegans* readily accumulates cholesterol to levels substantially higher than those present under standard culture conditions (Fig. S1A), we did not detect induction of any stress reporter in response to cholesterol excess (Fig. S1B). Therefore, we focused the remainder of the study on the consequences of cholesterol deficiency. To examine the dynamics of the response to dietary cholesterol depletion, we measured *tbb-6p::gfp* expression across decreasing dietary cholesterol concentrations over two generations while simultaneously monitoring animal development. We found that reporter induction was cholesterol concentration dependent. A ten-fold reduction in dietary cholesterol was sufficient to induce *tbb-6p::gfp* expression in the second generation (Fig. S2A), while nearly all animals still reached adulthood (Fig. S2B). These findings demonstrate that the transcriptional response is a more sensitive indicator of cholesterol deficiency than developmental or morphological characteristics. To determine whether the reporter responses reflect endogenous transcriptional changes, we next measured the expression of the corresponding endogenous genes by qPCR. Overall, endogenous transcript levels closely mirrored the reporter results. Upregulation of *tbb-6* and *sysm-1* provided independent, endogenous evidence of activation of the MAPK^mt^ and SEK-1–PMK-1 axes, respectively (Fig. 1E). The only exception was *nlp-29*, which was significantly upregulated by qPCR but not by reporter analysis, most likely reflecting differences in assay sensitivity. The upregulation of *nlp-29* likely results from the previously reported effects of cholesterol deficiency on molting and cuticle integrity ^29,30^.

To obtain a broader view of stress pathways associated with cholesterol deficiency, we performed a targeted qPCR screen of additional stress-related genes. The induction of *istr-1*, a second MAPK^mt^ target, and of three additional SEK-1–PMK-1 targets, together with the lack of induction of two other UPR^mt^ targets (Fig. S1C), further supports a model of selective stress-pathway activation during the CD. However, induction was not uniform even within the same pathway. For example, *rab-11.1*, a gene reported to function, like *tbb-6*, downstream of MAPK^mt^ signaling^24^, was not significantly induced (Fig. S1C). These findings suggest that the transcriptional output of mitochondrial surveillance is context-dependent and likely shaped by additional regulatory mechanisms. This analysis also identified further transcriptional responses, including induction of several *cyp* genes previously associated with mitochondrial dysfunction^31^. Taken together, these results demonstrate that in *C. elegans* CD activates two p38 MAPK pathways and elicits a coordinated transcriptional response. Based on these findings, we termed this coordinated transcriptional program the cholesterol deficiency stress response (CDSR), a genetically regulated response to cholesterol deficiency.

### Transcriptomic analysis reveals steroid-metabolism reprogramming and a signature resembling electron transport chain disruption under CD

In parallel to the targeted screen of stress pathway reporters, we sought to characterize in an unbiased manner the global transcriptional response to cholesterol deficiency. To this end, wild-type *C. elegans* were grown under cholesterol-depleted and cholesterol-replete conditions and subjected to RNA sequencing (RNA-seq) analysis (DataSet 1). We profiled first-generation day-one reproductive adults, whose development to adulthood on the cholesterol-depleted diet is suggested to be supported by maternally transmitted cholesterol^20^. Although animals from both conditions reached the reproductive adult stage, PCA clearly separated the two groups (Fig. 2A), demonstrating that cholesterol availability markedly alters gene expression. Volcano plot analysis revealed a strong asymmetry in the transcriptional response: whereas 1,866 genes were significantly upregulated in cholesterol-depleted animals, only 137 genes were downregulated (Fig. 2B). This finding is highly consistent with the reporter screen, in which cholesterol depletion, but not cholesterol excess, altered reporter expression (Figs. 1D and S1B). Among the most highly induced genes were two members of the *srlf* protein family of immunity-related genes, further supporting crosstalk between cholesterol depletion and innate immunity. Importantly, changes in expression levels of genes identified in the targeted reporter screen and qPCR (Fig. 1) were consistent with the RNA-seq results (Fig. 2B, inset table), demonstrating concordance between these complementary approaches.

**Figure 2.**
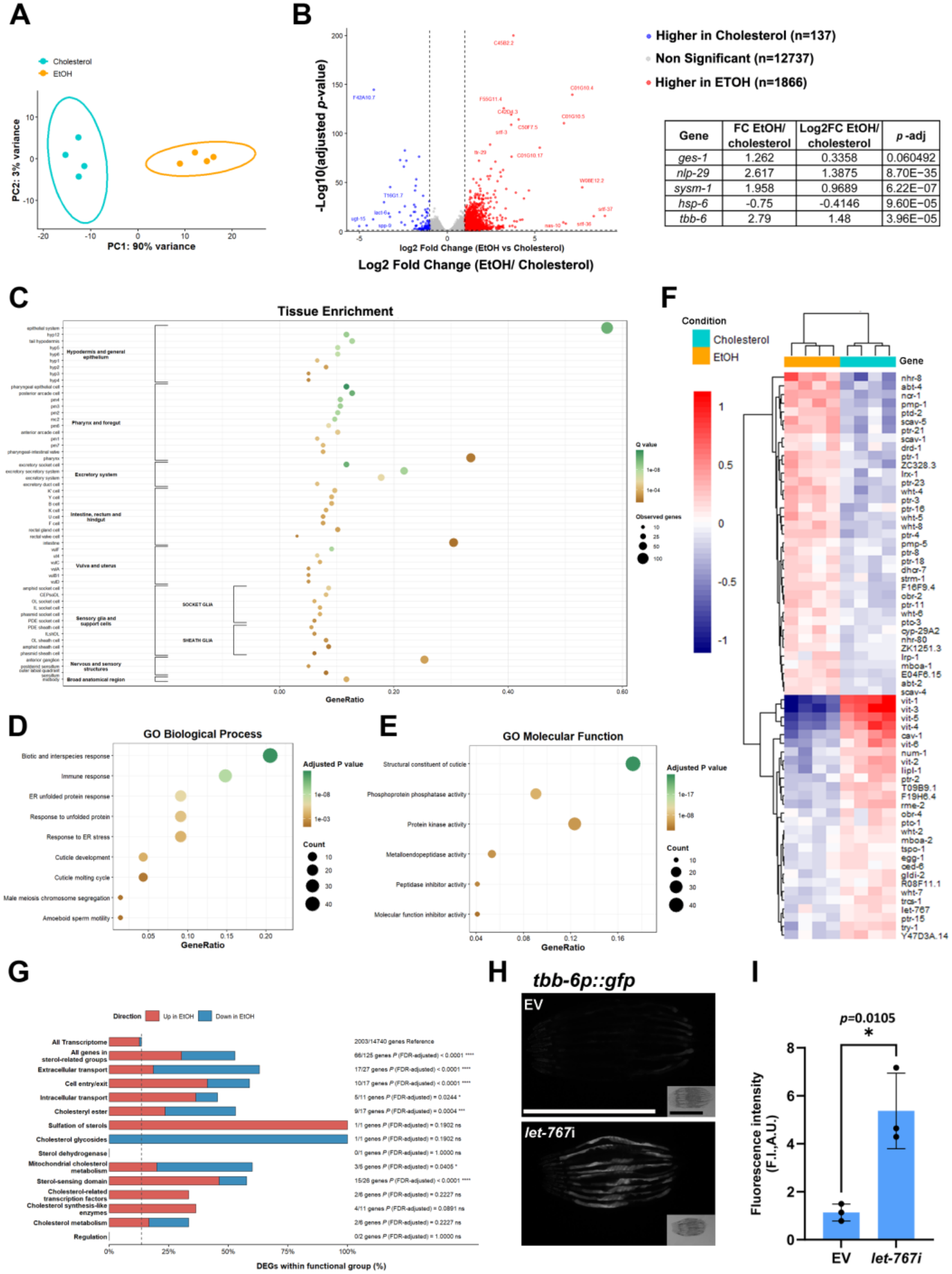
***C. elegans* reconfigures cholesterol metabolism in response to cholesterol availability. A.** Principal component analysis (PCA) of RNA-seq profiles from first-generation day-1 adult *C. elegans* grown under cholesterol-supplemented (13 µM) or cholesterol-depleted (EtOH vehicle) conditions. Ellipses indicate 95% confidence regions. **B.** Volcano plot of differential gene expression in cholesterol-depleted animals relative to cholesterol-supplemented controls, analyzed using DESeq2. Up-(n = 1,866) and down-regulated (n = 137) genes are indicated; the inset table lists fold change, log2 fold change and adjusted *P* value of the genes identified in Fig. 1. **C.** Tissue-enrichment analysis of differentially expressed genes using WormBase Tissue Enrichment Analysis tool. **D, E.** Gene Ontology (GO) enrichment analysis of differentially expressed genes, showing enriched biological processes **(D)** and molecular functions **(E)**. **F.** Hierarchical clustering heatmap of significantly differentially expressed genes identified from the *C. elegans* steroid-metabolism gene atlas (adjusted *P* < 0.05), excluding *lipl-5*. **G.** Functional-group analysis of differentially expressed genes associated with cholesterol and sterol metabolism, based on the *C. elegans* steroid-metabolism gene atlas. Statistical enrichment was assessed using two-sided Fisher’s exact tests against the remaining transcriptome, followed by Benjamini–Hochberg FDR correction. The numbers of differentially expressed genes and FDR-adjusted *P* values are indicated for each functional group. **H.** Representative fluorescence images of *tbb-6p::gfp* animals subjected to RNA interference (RNAi) targeting *let-767*, compared with empty-vector (EV) controls, under cholesterol-supplemented conditions. Scale bars, 1 mm. **I.** Quantification of *tbb-6p::gfp* fluorescence intensity following *let-767* RNAi compared with EV controls under cholesterol-supplemented conditions. Data are presented as mean ± SEM from three independent replicates (n = 3). Statistical significance was assessed using Student’s *t*-test.

To identify the tissues responding to cholesterol depletion, we performed tissue enrichment analysis of the RNA-seq data. The enriched signatures represented diverse tissues and cell types with distinct developmental origins, structural characteristics, and physiological functions (Fig. 2C). In addition to the epithelial system that is consistent with previous studies^30,32^ and the intestine that is in agreement with our reporter analysis (Fig. 1), tissue-enrichment analysis suggested enrichment in the head ganglion, glial sheath and socket cells, and the excretory system. In contrast, muscles and the germ line were not enriched, suggesting that the transcriptional response is highly tissue-specific. The preferential enrichment of tissues with elaborate membrane structures, including neurons, glia, and excretory cells, suggests a role for cholesterol in membrane integrity and dynamics similar to that described in vertebrates. Biological process enrichment analysis identified immune-related pathways, along with terms associated with the ER unfolded protein response, cuticle development and molting, and sperm function (Fig. 2D). Molecular-function analysis highlighted terms related to structural constituents, protein kinase activity, and phosphatase activity, consistent with the effects of cholesterol deficiency on cuticle integrity^26,29^ and with p38 MAPK activation (Fig. 1).

Our transcriptomic analysis indicates that cholesterol depletion leads to genome-wide changes in the transcriptomic landscape of *C. elegans*. Thus, we next asked whether this response extended to genes involved in the metabolism of steroids by analyzing our manually curated library of 150 *C. elegans* genes that show sequence similarity to human genes of sterol metabolism (Table S1). Clustering analysis identified two major transcriptional modules of distinct groups of steroid-metabolism genes that were upregulated or downregulated (Fig. 2F). Genes with experimentally established roles in *C. elegans* sterol metabolism were differentially regulated, with *strm-1*^22^ and *nhr-8*^33^ upregulated during cholesterol deficiency and *let-767*^34^ downregulated. Notably, six of the ten most strongly downregulated genes under CD are vitellogenins (*vit*)^35^, which play a role in lipid transport (Fig. 2F), suggesting that cholesterol availability orchestrates its own transport through transcriptional regulation. This finding was further supported by enrichment analysis, which revealed a significant overrepresentation of genes encoding proteins of extra- and intracellular cholesterol transport and cell entry (Fig. 2G). In addition, the modest but significant enrichment of mitochondrial cholesterol-metabolism genes upon changes in cholesterol availability (Fig. 2G) suggests a change in mitochondrial cholesterol homeostasis. To place the expression profile in a functional context, we used RNAi to knock down genes from the curated steroid-metabolism atlas whose expression was altered by cholesterol availability and monitored *tbb-6p::gfp* expression as a reporter of impaired cholesterol metabolism. Silencing of *let-767* significantly increased reporter expression (Fig. 2H, I), highlighting its role in sterol metabolism and the use of the *tbb-6p::gfp* reporter as a marker of impaired steroid metabolism in *C. elegans*.

Together, transcriptomic profiling, tissue enrichment analysis, and functional RNAi screening reveal that cholesterol depletion elicits a coordinated, tissue-specific transcriptional program that remodels sterol metabolism in *C. elegans*.

### Cholesterol deficiency impairs mitochondrial homeostasis

To understand the physiological outcome of cholesterol deficiency, we compared the RNA-seq results to published expression datasets of *C. elegans* mutants and RNAi studies using the WormExp tool^36^. The expression dataset most similar to the cholesterol-deficiency signature was from RNAi of NDUFB7, which encodes a subunit of mitochondrial respiratory complex I^37^. Several additional genes related to respiration and energy metabolism ranked by WormExp among the top ten candidates, including *nuo-6* and *isp-1*, which encode subunits of complexes I and III, respectively^38^, and *aak-2*, which encodes a catalytic subunit of AMPK, a central regulator of cellular energy status^39^ (Fig. 3A). To place this expression signature in a mitochondrial context, we compared our dataset with the human mitochondrial gene inventory in MitoCarta 3.0, a curated resource of mitochondrial genes and pathways. Consistent with our transcriptomic screens and WormExp analysis, gene sets related to mitochondrial dynamics, surveillance, and OXPHOS were significantly enriched (Fig. 3B).

**Figure 3.**
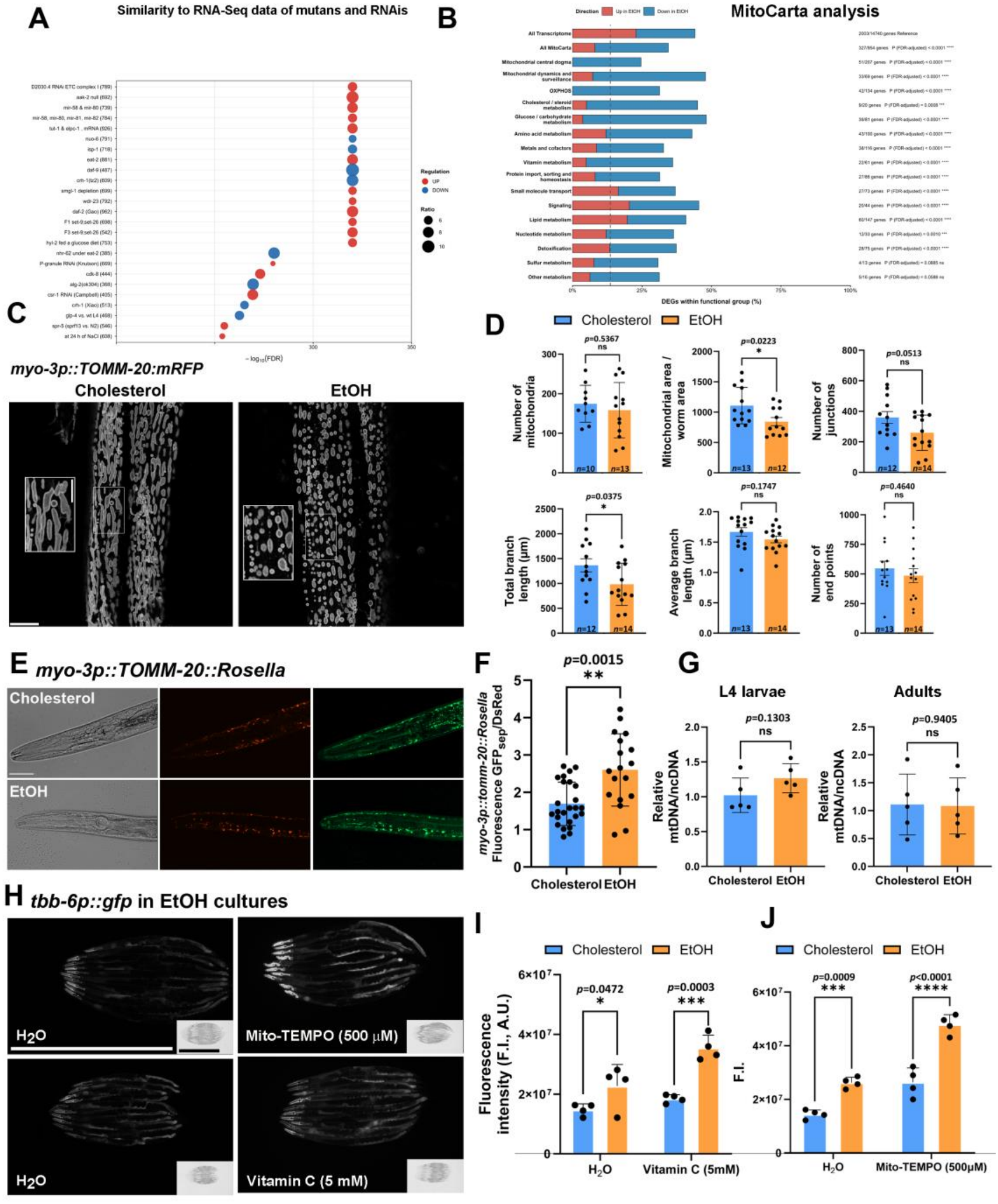
Cholesterol deficiency impairs mitochondrial homeostasis. **A.** WormExp enrichment analysis comparing the transcriptional response to cholesterol depletion with published *C. elegans* mutant and RNAi-associated gene-expression datasets. **B.** Functional-group analysis of differentially expressed genes that encode mitochondrial proteins based on comparison of the MitoCarta database to the *C. elegans* transcriptome. Bars show the percentage of differentially expressed genes within each MitoCarta functional group, divided into genes up- and downregulated in cholesterol-depleted (EtOH) animals; the dashed line indicates the proportion across the whole transcriptome. Enrichment was assessed using two-sided Fisher’s exact tests followed by Benjamini–Hochberg correction; FDR-adjusted *p*-values are indicated for each group. **C.** Representative fluorescence images of the mitochondrial network in the body wall muscles of *C. elegans*; insets show magnified regions. Scale bars, 10 µm and 5 µm (insets). **D.** Quantification of mitochondrial morphology; each point represents one animal (n = 10–14 per condition, depending on the parameter). Data are presented as mean ± SEM. Statistical significance was assessed using Student’s *t*-tests. **E.** Representative images of animals expressing the mitophagy reporter (bright-field, DsRed and GFP channels), scale bar, 40 µm. **F.** Quantification of the GFP^sep^/DsRed fluorescence ratio in adult animals expressing the mitophagy reporter. Fluorescence intensities were measured in the head region, background-subtracted for each channel, and expressed as the GFP^sep^/DsRed ratio. **G.** Relative mitochondrial DNA (mtDNA) content normalized to nuclear DNA (ncDNA), measured by quantitative PCR in L4 larvae and young adult N2 animals. Data are presented as mean ± SEM from five independent biological replicates per condition (n = 5). Statistical significance was assessed using Student’s *t*-tests. **H.** Representative fluorescence images of *tbb-6p::gfp* animals treated with Mito-TEMPO or vitamin C, compared with water-treated controls. Insets show corresponding bright-field images. Scale bars, 1 mm. **I–J.** Quantification of *tbb-6p::gfp* fluorescence intensity following treatment with vitamin C (I) or Mito-TEMPO (J); n = 4 biological replicates. Statistical significance was assessed using ordinary two-way ANOVA followed by Šídák’s multiple-comparisons test. ns, not significant.

Based on the transcriptional link between CD and mitochondrial gene expression, we next examined how CD affects different aspects of mitochondrial biology. The mitochondrial network in cholesterol-depleted animals appeared more fragmented than in control animals (Fig. 3C). Consistent with this observation, quantitative analysis showed significant reductions in both the ratio of mitochondrial area to worm area and total mitochondrial branch length (Fig. 3D). Mitochondrial number, junction number, and average branch length did not differ significantly, suggesting that the effects were selective across the network features measured. Cholesterol depletion has been reported to induce macroautophagy in mammalian cells^40^, prompting us to ask whether cholesterol deficiency also affected mitophagy in *C. elegans*. To monitor mitophagy, we used the *myo-3p::TOMM-20::Rosella* reporter, whose pH-sensitive GFP signal is quenched upon delivery to acidic lysosomes while pH-insensitive DsRed provides a reference^41^. The GFP^sep^/DsRed ratio was higher in cholesterol-deficient animals, arguing against widespread induction of mitophagy upon cholesterol deficiency (Fig. 3E, F). To assess whether the less extensive mitochondrial network was accompanied by a change in mtDNA content, we measured mtDNA relative to nuclear DNA. We detected no significant difference in this ratio between cholesterol-deficient and control animals at either the L4 or young-adult stage (Fig. 3G). Thus, the morphological changes were not accompanied by a detectable change in mtDNA content. Because disruption of the electron transport chain can increase mitochondrial reactive oxygen species (ROS), which may activate mitochondrial stress pathways^42^, we tested whether ROS contributes to *tbb-6p::gfp* induction. We treated reporter-expressing animals with Mito-TEMPO, a mitochondria-targeted superoxide scavenger, or vitamin C, a general antioxidant. In both treatments, the reporter signal was higher in the antioxidant-supplemented animals (Fig. 3H–J), suggesting that increased mitochondrial ROS is unlikely to be the primary trigger of *tbb-6p::gfp* induction under CD.

### PMK-3 and KLF-2 form a signaling axis that protects *C. elegans* from the effect of CD

The induction of the *tbb-6* and *sysm-1* reporters suggested that multiple stress pathways are activated in response to cholesterol deficiency in *C. elegans*. We therefore performed a targeted genetic screen (Fig. 4A) to determine the functional relevance of the pathways identified by the reporter screen under conditions of cholesterol depletion. As a positive control for the effectiveness of the screen, we analyzed different combinations of mutations in *ncr-1* and *ncr-2*^43^, which are the *C. elegans* orthologs of the mammalian Niemann-Pick cholesterol transporters. As reported^43^, *ncr-1*; *ncr-2* double mutants grown without cholesterol exhibited developmental arrest at the first generation (Fig. 4B, C), validating the sensitivity of the screen. Because MAPK^mt^ was shown to be linked to mitochondrial dysfunction^24^, we first examined the involvement of the canonical mitochondrial surveillance pathway, the UPR^mt^, in the response to CD. Consistent with our integrated transcriptional analyses, which revealed no induction of UPR^mt^ target genes under cholesterol-deficient conditions, mutations that either disrupt^26^ or constitutively activate^44^ the major regulator of this pathway, the transcription factor ATFS-1, did not affect animal development (Fig. 4A). We next tested whether genetic disruption of the stress pathways responsible for *tbb-6* and *sysm-1* reporter upregulation affects animal development under conditions of CD. Analysis of the three upstream components of the MAPK^mt^ pathway identified its terminal kinase, PMK-3, as a functional regulator of the CDSR (Fig. 4A). Unlike wild-type animals, approximately half of the *pmk-3* mutants failed to reach adulthood within three days in the absence of cholesterol (Fig. 4A, B). In contrast, inactivation of the SEK-1–PMK-1 axis, which regulates *sysm-1* expression^45^, did not affect development under cholesterol-deficient conditions (Fig. 4A). Although the SEK-1–PMK-1 pathway was not identified as functionally required in the primary screen, *sek-1*; *pmk-3* double mutants displayed a more severe developmental delay or arrest than *pmk-3* single mutants (Fig. 4B, C). This suggests a functional crosstalk and possible redundancy between the two p38 MAPK pathways. These findings further support the selective functional role of specific mitochondrial surveillance pathways in response to cholesterol deficiency.

**Figure 4.**
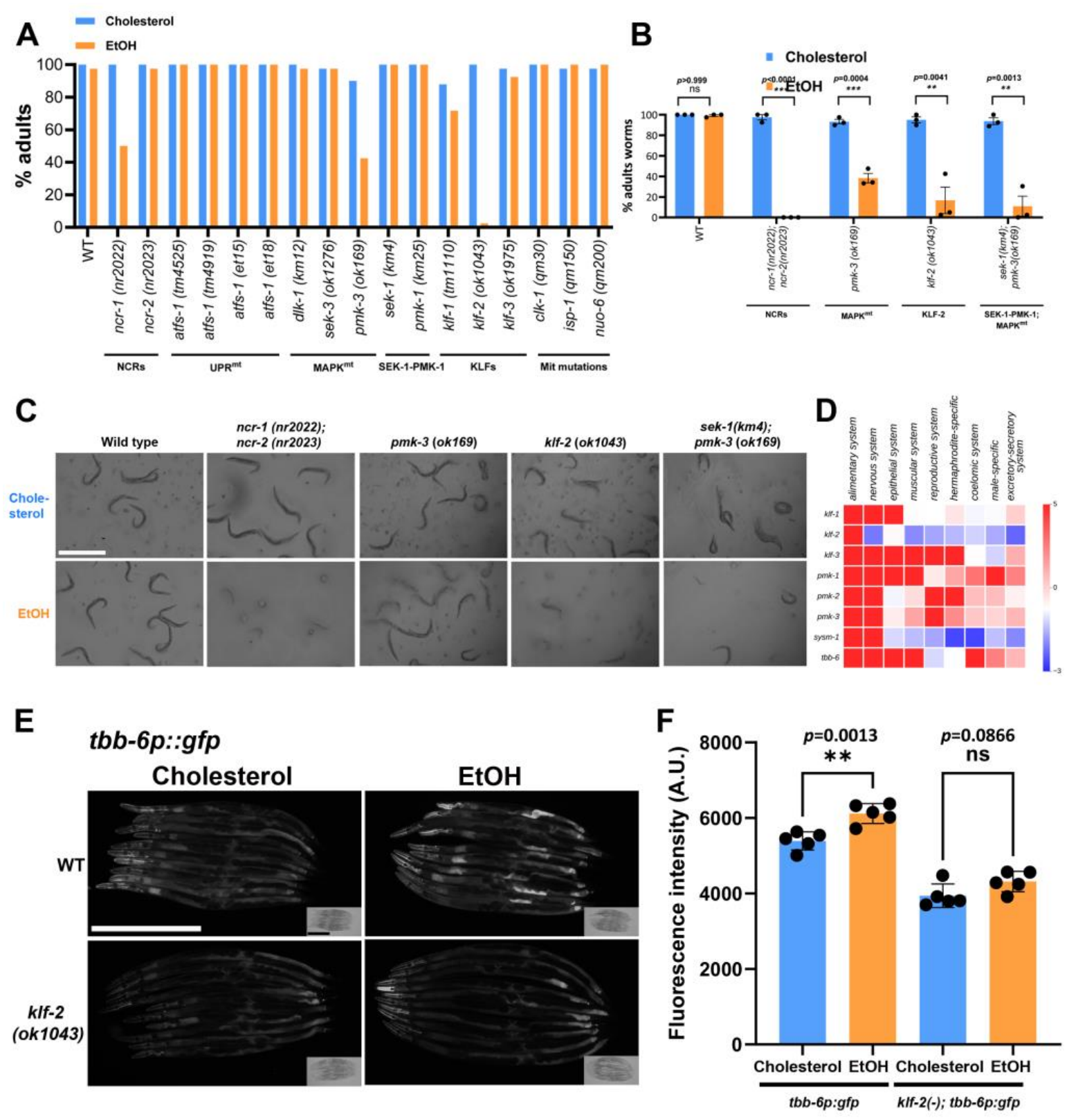
PMK-3 and KLF-2 have protective roles in cholesterol deficiency. **A.** Genetic screen of the indicated stress-response, cholesterol-homeostasis, and mitochondrial mutants under cholesterol-supplemented or cholesterol-depleted conditions. Bars show the percentage of adult animals; the primary screen was performed once**. B.** Analysis of screen candidates; n = 3 biological replicates; Student’s *t*-test (Mann–Whitney test for wild type). **C.** Representative bright-field images of the strains analyzed in B. Scale bar, 1 mm. **D.** Tissue-level expression profiles of the *klf* genes across major anatomical systems, data obtained from the *C. elegans* expression tissue database^71^. **E.** Representative fluorescence images of *tbb-6p::gfp* in wild-type and *klf-2(ok1043)* animals grown under cholesterol-supplemented or cholesterol-depleted conditions. Insets show corresponding bright-field images. Scale bars, 0.5 mm. **F.** Quantification of *tbb-6p::gfp* fluorescence intensity in the animals shown in E; n = 5 biological replicates per condition and were analyzed using one-way ANOVA followed by Šídák’s multiple-comparisons test.

RNAi-mediated knockdown of electron transport chain (ETC) genes linked PMK-3 activity to the upregulation of *tbb-6* transcription under conditions of impaired mitochondrial homeostasis^24^. However, the transcription factor acting downstream of PMK-3 and upstream of *tbb-6* expression remains unknown. A recent study suggested that mitochondrial stress activates PMK-3, which in turn triggers a transcriptional response through the Krüppel-like transcription factor KLF-1 in *C. elegans*^31^. We therefore hypothesized that CDSR similarly involves activation of one of the three *C. elegans* KLF transcription factors. To test this possibility, we examined mutants of the three *klf* genes under cholesterol-deficient conditions. *klf-2* mutant animals exhibited severe developmental arrest in cholesterol-depleted cultures, whereas these animals completed development normally under cholesterol-supplemented conditions (Fig. 4A–C). In contrast, *klf-1* and *klf-3* mutants developed to the adult stage irrespective of cholesterol availability. Given the potential interaction between CD and the ETC, we tested several partial loss-of-function mutants in ETC genes but detected no effect of cholesterol depletion on their growth. The tissue-specific expression patterns of the three KLF transcription factors further supported a role for KLF-2 in CDSR. Whereas *klf-1* and *klf-3* are more broadly expressed (Fig. 4D), *klf-2* expression is largely restricted to the intestine, the site of expression of *tbb-6p::gfp* (Fig. 1C, D). To test whether KLF-2 acts downstream of PMK-3 to promote *tbb-6* expression, we measured *tbb-6p::gfp* reporter expression in the few reporter-carrying *klf-2* mutants that reached adulthood in cholesterol-depleted cultures at the same time as the wild-type animals. Unlike in wild-type animals, CD did not significantly increase reporter expression in *klf-2* mutants (Fig. 4E, F). This finding supports a role for KLF-2 in linking PMK-3 activation to the transcriptional upregulation of *tbb-6* during CDSR. The modest, statistically nonsignificant increase in reporter expression observed in *klf-2* mutants may reflect a contribution from other KLF family members to the CDSR.

Collectively, these results support a model in which cholesterol deficiency activates MAPK^mt^, culminating in activation of PMK-3, the pathway’s terminal kinase. PMK-3 then acts through the transcription factor KLF-2 to promote *tbb-6* expression, thereby contributing to the adaptive response of *C. elegans* to CD.

### Metabolic mapping pinpoints C4-methyl sterols as essential for mitochondrial homeostasis

Upregulation of *tbb-6* expression suggests that either cholesterol itself or one of its downstream metabolites is critically required for the regulation of CDSR. To determine which steroid is required for this regulation, we performed a targeted metabolic screen based on two independent CDSR readouts: induction of the *tbb-6p::gfp* reporter and developmental arrest of *klf-2* mutant animals under CD. To this end, we assembled a library of steroids representing the major branches of cholesterol metabolism in *C. elegans*. These included the immediate cholesterol byproduct 7-dehydrocholesterol, the steroid hormones Δ^4^- and Δ^7^-dafachronic acids^46^, the C4-methyl sterol lophanol, which is chemically closely related to lophenol, as well as cholest-4-en-3-one, an intermediate upstream of both branches^17,18^ (Fig. 5A). Supplementation with either Δ^4^- or Δ^7^-dafachronic acid did not suppress *tbb-6p::gfp* induction (Fig. 5B, C), suggesting that the steroid hormone branch is dispensable for CDSR regulation. Supplementation with either Δ^4^- or Δ^7^-dafachronic acid rescued the growth arrest of *ncr-1*; *ncr-2* double mutants, indicating that both hormones were bioactive (Fig. S2C). In contrast, supplementation with cholest-4-en-3-one or lophanol suppressed *tbb-6p::gfp* induction to levels comparable to those observed in cholesterol-supplemented animals (Fig. 5B, C), identifying the C4-methyl sterol branch as a key regulator of CDSR. Intriguingly, supplementation with 7-dehydrocholesterol did not suppress CDSR. This suggests the existence of a 7-dehydrocholesterol-independent route of C4-methyl sterol metabolism in *C. elegans*. Consistent with the reporter analysis, supplementation with cholest-4-en-3-one or lophanol restored development of *klf-2* mutants under cholesterol-deficient conditions to a level comparable to that in cholesterol-supplemented animals (Fig. 5D, E), whereas Δ^4^- and Δ^7^-dafachronic acid had no effect. Unexpectedly, 7-dehydrocholesterol also supported the development of *klf-2* mutants (Fig. 5E), although it did not suppress *tbb-6p::gfp* induction (Fig. 5B, C).

**Figure 5.**
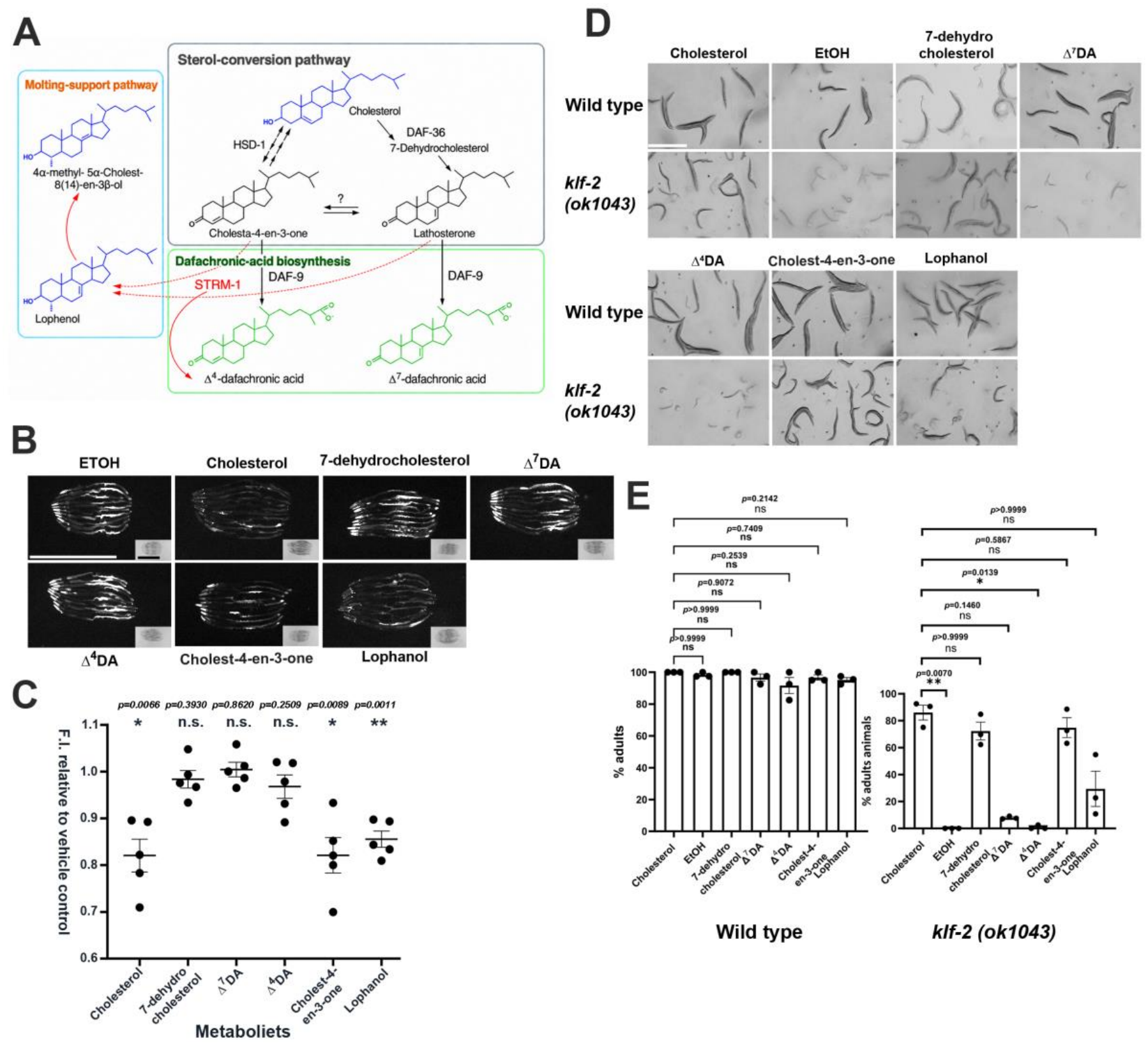
A C4-methyl sterol suppresses CDSR and supports development under CD. **A.** Schematic representation of cholesterol metabolism in *C. elegans*, highlighting the sterol-conversion pathway, molting-support pathway, and dafachronic acid biosynthesis. Enzymes and proposed conversion steps are indicated. **B.** Representative fluorescence images of *tbb-6p::gfp* animal cultures with different supplemented sterols. Scale bars, 1 mm. **C.** Quantification of *tbb-6p::gfp* fluorescence intensity relative to the EtOH vehicle control; n = 5. Kruskal–Wallis test with Dunn’s post hoc test against the EtOH vehicle control was used. **D.** Representative bright-field images of *klf-2* mutants from the metabolic screen. Scale bars, 1 mm. **E.** Percentage of animals reaching adulthood under different dietary conditions (left, wild type; right, *klf-2(ok1043)* mutants). Data are presented as mean ± SEM from three independent biological replicates (n = 3). Kruskal–Wallis tests were used with multiple comparisons against the cholesterol-supplemented control, performed separately for each genotype.

Together, the two screening approaches indicate that C4-methyl sterols and cholest-4-en-3-one, rather than cholesterol itself, can suppress CDSR and support mitochondrial homeostasis.

### Cholesterol deficiency reconfigures core metabolic pathways of energy production

To investigate the mechanistic basis of the crosstalk between CD and loss of mitochondrial homeostasis, we profiled the lipidome and metabolome of cholesterol-deficient *C. elegans*. We first used thin-layer chromatography (TLC) to obtain an overview of the overall lipid profile upon CD. Consistent with the cholesterol measurements (Fig. 1A, B), the cholesterol band was reduced in cholesterol-depleted animals (Fig. 6A). TLC also revealed changes in the phospholipid profile, with some bands increasing in intensity and others decreasing. We then used liquid chromatography–mass spectrometry (LC–MS) to identify the lipid species altered under cholesterol-depleted conditions. This analysis showed clear clustering by dietary condition (Fig. 6B) and identified 100 lipids that increased and 37 that decreased in abundance under CD (Fig. 6C). Cholesterol and its metabolite cholest-4-en-3-one were strongly reduced in cholesterol-deficient animals (Fig. 6C, D), validating the dietary conditions of the cultures and the method used for profiling. Other endogenous sterol-related compounds in C. elegans, including steroid hormones, lophenol, lophanol, and cholesteryl esters, were not detected, likely because their levels were below the detection limit. Because cholest-4-en-3-one is required for CDSR regulation (Fig. 5B, C, E), its reduced abundance under CD may help explain the disruption of mitochondrial homeostasis associated with CDSR activation.

**Figure 6.**
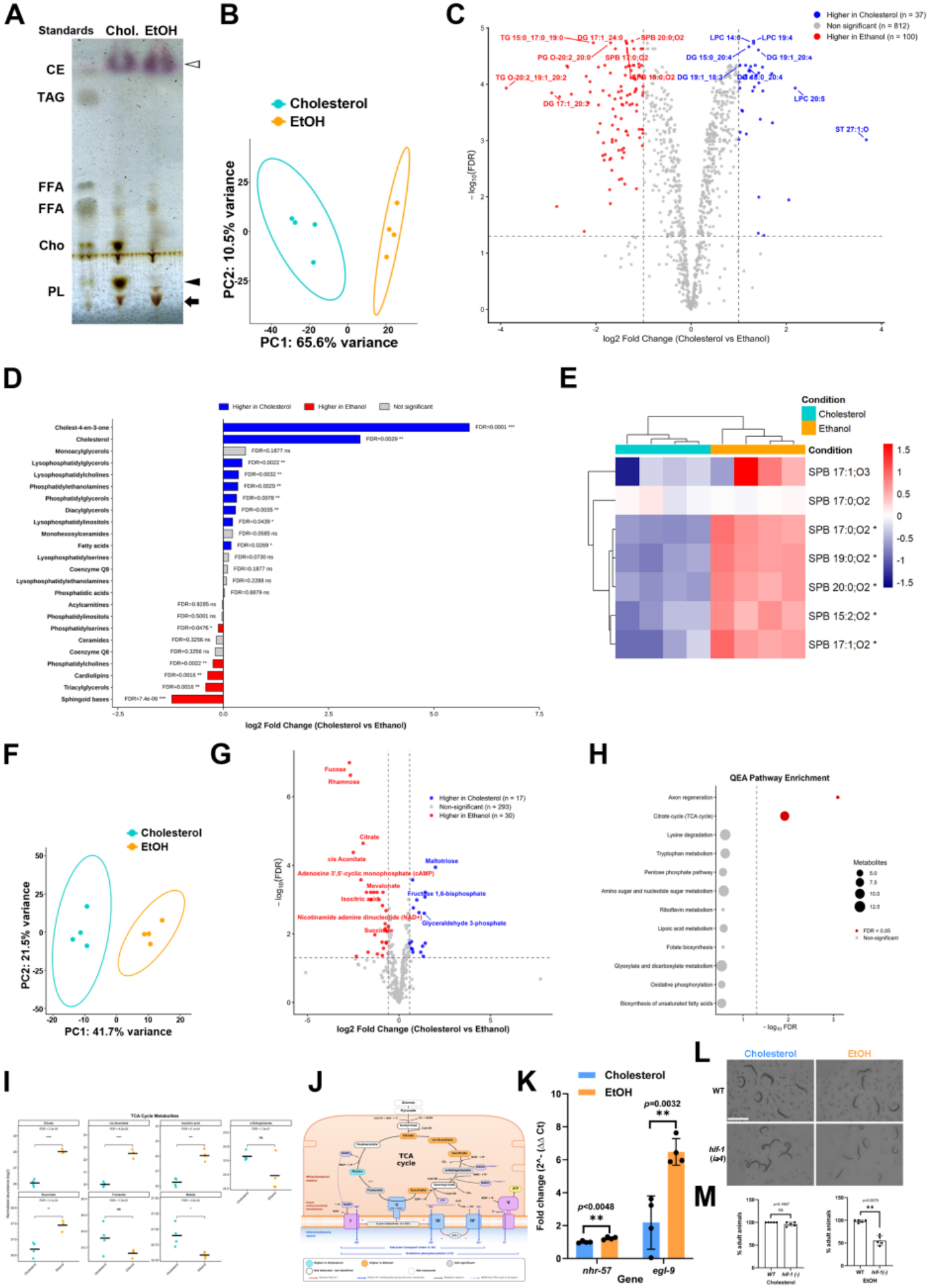
Cholesterol deficiency remodels the TCA cycle in *C. elegans*. **A.** Representative thin-layer chromatography of lipid extracts from animals grown under cholesterol-supplemented (13 µM) or cholesterol-depleted (EtOH vehicle) conditions, alongside lipid standards. Cholesteryl esters (CE), triacylglycerols (TAG), free fatty acids (FFA), cholesterol (Cho), and phospholipids (PL) are indicated. **B.** PCA of lipidomic profiles from cholesterol-supplemented and cholesterol-depleted animals. Each point represents one independent biological replicate (n = 4 per condition), ellipses indicate 95% confidence regions. **C.** Volcano plot showing differential lipid abundance between cholesterol-supplemented and cholesterol-depleted animals. Differential abundance was defined as FDR-adjusted *P* < 0.05 and |log₂ fold change| > 1, calculated as [cholesterol-depleted relative to cholesterol-supplemented]. **D.** Family-level comparison of lipid abundance between cholesterol-supplemented and cholesterol-depleted animals. Horizontal bars represent log2 fold changes; FDR-adjusted *P* values are indicated for each lipid family. **E.** Hierarchical clustering heatmap of sphingoid-base lipid species (SPB family) across cholesterol-supplemented and cholesterol-depleted conditions. Columns represent four independent biological replicates per condition, and rows represent individual lipid species. Lipid species and samples were hierarchically clustered. **F.** PCA of polar metabolomic profiles from cholesterol-supplemented and cholesterol-depleted animals. Each point represents one independent biological replicate (n = 4 per condition). Ellipses indicate 95% confidence regions. **G.** Volcano plot showing differential polar-metabolite abundance between cholesterol-supplemented and cholesterol-depleted animals. Differential abundance was assessed using FDR-adjusted *P* values. Selected metabolites associated with central carbon metabolism and related metabolic pathways are labeled. **H.** Quantitative enrichment analysis (QEA) of metabolite-associated KEGG pathways. Pathways are ranked according to −log10(FDR-adjusted *P* values). The dashed vertical line indicates the significance threshold. **I.** Relative abundances of selected tricarboxylic acid (TCA) cycle metabolites in the different dietary conditions. Horizontal bars indicate the mean, and FDR values are indicated. **J.** Schematic representation of TCA cycle metabolites integrating changes in metabolite abundance under the different dietary conditions. **K.** Relative expression levels of HIF-1 targets (*nhr-57* and *egl-9*), measured by RT-qPCR; Student’s *t*-test was used for both genes. **L.** Representative bright-field images of wild-type (WT) and *hif-1* mutant animals, scale bar, 1 mm. **M.** Percentage of animals reaching adulthood in wild-type and *hif-1* mutant populations under different dietary conditions; the Mann–Whitney test was used for both graphs.

Consistent with the TLC analysis, LC–MS profiling revealed changes in several phospholipid classes under CD. Phosphatidylcholines (PC) and phosphatidylserines (PS) increased, whereas phosphatidylethanolamines (PE), phosphatidylglycerols (PG), and several lysophospholipid classes decreased, indicating selective lipid remodeling rather than a uniform change in membrane phospholipid abundance (Fig. 6A, D). A similarly selective pattern was observed in the sphingolipid family as sphingoid bases increased, whereas ceramides and monohexosylceramides were not significantly altered (Fig. 6C–E). The abundance of sphingolipids also increased following cholesterol depletion in *Drosophila melanogaster*^47^ and cultured human cells^48^, suggesting that membrane-sphingolipid remodeling may be a conserved response to CD in animals. These widespread changes in the abundance of membrane lipids point to a role for cholesterol and its derivatives in *C. elegans* membrane biology. Notably, cardiolipin (CL), a major phospholipid of the IMM, was also increased under cholesterol-deficient conditions. Although residual *E. coli* could contribute to the CL signal, approximately 88% of the normalized signal came from species containing C20:3 and/or C20:4 acyl chains—a profile characteristic of *C. elegans* CL, whereas bacterial CL more commonly contains shorter and odd-chain acyl chains (DataSet 2). The increase therefore reflects endogenous *C. elegans* CL, although minor bacterial contribution cannot be excluded. As in mammals^49^, increased CL abundance under CD may stem from a response to altered IMM composition and organization, consistent with the transcriptomic signature of ETC disruption (Fig. 3A).

To elucidate the metabolic basis of the mitochondrial dysfunction and stress-response activation associated with CD, we performed global metabolomic profiling focused on water-soluble molecules (DataSet 3). The clear separation between the metabolomes of the two dietary conditions showed that cholesterol availability broadly shapes the metabolic state of *C. elegans* (Fig. 6F). Analysis of metabolites identified with high confidence (Level A) revealed asymmetric changes in abundance, with 30 metabolites increased and 17 decreased in cholesterol-deficient animals (Fig. 6G). Pathway-enrichment analysis identified axon regeneration and the TCA (tricarboxylic acid) cycle as the two significantly enriched pathways (Fig. 6H). CD produced an intriguing pattern of TCA-cycle metabolite changes. Citrate, cis-aconitate, isocitrate, and succinate levels increased; malate levels decreased, whereas oxaloacetate and succinyl-CoA levels were not significantly changed (Fig. 6I, J). The accumulation of succinate and its upstream intermediates, together with reduced malate, is consistent with altered metabolism at or downstream of succinate, potentially involving succinate dehydrogenase (Complex II).

Because in HEK293 cells succinate accumulation has been shown to activate the Hypoxia-Inducible Factor 1 (HIF-1)^50^, we asked whether succinate accumulation can activate HIF-1 in response to CD in *C. elegans*. To this end, we examined the expression of HIF-1 target genes under cholesterol-deficient conditions. Consistent with this hypothesis, the HIF-1 target genes *nhr-57* and *egl-9*^51^ were significantly upregulated under cholesterol-deficient conditions (Fig. 6K). To test whether HIF-1 activity has a functional role under these conditions, we compared the development of wild-type and *hif-1* loss-of-function mutant animals. Loss of *hif-1* had no significant effect under cholesterol-supplemented conditions but reduced the proportion of animals reaching adulthood under CD (Fig. 6L, M), indicating that HIF-1 is specifically required for normal development when cholesterol is limiting.

Together, these findings support a model in which CD alters the IMM, leading to perturbation of TCA-cycle metabolism and, consequently, to the activation of the MAPK^mt^ and HIF-1 pathways to cope with the detrimental effects of cholesterol-deficient conditions.

## DISCUSSION

We characterize the integrated response to CD in *C. elegans* at the systems level and define it as the CDSR. The CDSR includes altered expression of sterol metabolism and transport genes, suggesting feedback regulation of cholesterol homeostasis, as well as transcriptional changes in neurons, glia, and the excretory cell, implicating cholesterol in tissue membrane organization. In addition, the CDSR includes the activation of a protective PMK-3–KLF-2–TBB-6 signaling axis that is attenuated by C4-methyl sterol supplementation. Integrated transcriptomic and metabolomic analyses revealed that CD elicits a coordinated remodeling of cardiolipin abundance and TCA cycle metabolism, suggesting broad disruption of mitochondrial metabolic homeostasis upon CD. This metabolic remodeling is accompanied by activation of a protective HIF-1 response. Together, these findings link cholesterol levels to the core metabolic and energetic state of animals.

Our global and targeted analyses identified activation under CD of two p38 MAPK branches with distinct biological associations, namely the mitochondrial-surveillance pathway MAPKmt and the immune-related SEK-1–PMK-1 pathway^52^ (Figs. 1 and S1). Supporting this distinction, our transcriptomic analysis revealed enrichment of immune-related processes among genes induced under CD (Fig. 2D), a response likely mediated by SEK-1–PMK-1. By contrast, the similarity between the CD-induced expression signature and that associated with ETC disruption is consistent with MAPK^mt^ activation in response to mitochondrial perturbation. However, the results in Fig. 4B raise the possibility that the two branches partially overlap in protecting against CD. A similar combination of selective and potentially overlapping roles may apply to KLF proteins. KLF-2 is required for development under CD and for *tbb-6* induction (Fig. 4A–C, E, F), whereas KLF-1 has been implicated downstream of PMK-3 in responses to other forms of mitochondrial stress^31^. Thus, the KLF proteins may regulate distinct aspects of the mitochondrial stress response while partially overlapping in the regulation of *tbb-6*. MAPK^mt^ has been functionally linked to lifespan extension following disruption of mitochondrial bioenergetics^20^; our findings show that it also contributes to protection from CD. Our data suggest that altered mitochondrial metabolism may be a common trigger for MAPK^mt^ activation in both contexts. The two MAPK^mt^ targets induced in response to CD, *tbb-6* and *istr-1*, are not established mitochondrial effectors; thus, their induction does not explain how MAPK^mt^ supports mitochondrial homeostasis. Further studies are needed to identify the MAPK^mt^ target genes that mediate protection from CD and mitochondrial bioenergetic disruption.

Notably, upon cholesterol deficiency, six of the ten most strongly downregulated genes encoded vitellogenin lipid transporters, suggesting that cholesterol availability may regulate its own transport. This expression pattern may reflect an evolutionarily conserved adaptation to external sterol supply in sterol-auxotrophic organisms and cells, including specific neurons in the adult human brain^53^. In mammals, a major homeostatic mechanism regulating cholesterol levels is feedback control of HMG-CoA reductase (HMGCR) expression, which promotes cholesterol synthesis when cellular cholesterol is low^3^. In contrast, our transcriptomic analysis shows that *hmgr-1*, the *C. elegans* ortholog of HMGCR, is not upregulated by cholesterol deficiency. This difference is consistent with the sterol auxotrophy of *C. elegans*, which cannot compensate for cholesterol deficiency by increasing endogenous cholesterol synthesis. Tissue-specific enrichment analysis highlighted neurons and glia, cells with elaborate processes and specialized membrane compartments54, as cells with altered transcriptional response to changes in cholesterol levels. In mammals, astrocytes synthesize and supply cholesterol to neurons, supporting synapse formation and function^55^. These findings raise the possibility that cholesterol or its derivatives have cell-specific structural roles in *C. elegans*, particularly in neurons and glia. The identification of axon-regeneration-related processes in the metabolomic enrichment analysis supports this possible role as well as the reported role of MAPK^mt^ in axon regeneration^56^. The glial signal points to a possible role for *C. elegans* glia as local sterol reservoirs that support neurons, reminiscent of glial lipid support in mammals.

Our lipidomic analysis shows that cholesterol and cholest-4-en-3-one were markedly reduced in cholesterol-deficient animals (Fig. 6C, D). The ability of cholest-4-en-3-one and lophanol to suppress *tbb-6p::gfp* induction and rescue developmental arrest in *klf-2* mutants provides complementary evidence that these sterols act downstream of cholesterol in regulating mitochondrial homeostasis. The reported roles of these steroids in molting and cuticle integrity^22^ are consistent with the enrichment of cuticle-development and molting terms in the transcriptomic signature of cholesterol-depleted animals (Fig. 2D–E). We therefore considered whether the ability of cholest-4-en-3-one and lophanol to suppress *tbb-6p::gfp* induction and rescue developmental arrest in *klf-2* mutants (Fig. 5) might reflect indirect effects mediated by restoration of cuticle integrity. However, several observations argue against this explanation. Intestinal-restricted expression of *pmk-3* and *klf-2* (Fig. 4D), together with the effects of CD on mitochondrial metabolism, including the TCA cycle (Fig. 6H–I), is consistent with a broader mitochondrial basis for MAPK^mt^ activation. The lipidomic analysis further supports this connection, showing increased cardiolipin abundance under CD (Fig. 6D). Cardiolipin is concentrated in the IMM, where it contributes to cristae organization and supports respiratory-chain function and oxidative phosphorylation^57^. Thus, the increase in cardiolipin abundance likely reflects a response to altered IMM architecture. In mammalian steroidogenic cells, cardiolipin can stimulate mitochondrial cholesterol side-chain cleavage and steroid production^58^. This mechanism may not be conserved in *C. elegans*, in which dafachronic acid biosynthesis is suggested to occur outside mitochondria^23^. Thus, the increase in cardiolipin abundance in CD may point to a broader, evolutionarily conserved function of steroids in maintaining IMM structure and function.

Together, the multi-omics data point to extensive remodeling of mitochondrial function under cholesterol-deficient conditions. This response includes a transcriptional signature associated with complex I inhibition (Fig. 3A), changes in mitochondrial structure (Fig. 3C, D), altered TCA-cycle metabolism closely coupled to electron transport (Fig. 6H–J), and induction of HIF-1 target genes (Fig. 6K), together with a protective role for HIF-1 (Fig. 6L, M). A link between ETC impairment, ROS accumulation, and activation of a protective HIF-1 response has been proposed in *C. elegans*^59^. However, mitochondria-targeted antioxidant supplementation did not suppress *the tbb-6p::gfp* signal (Fig. 3H–J), suggesting that mitochondrial ROS accumulation is unlikely to trigger this response. Thus, our findings suggest that HIF-1 can also be activated in a mechanism that is at least partly independent of ROS.

As in mammals, *C. elegans* encodes proteins implicated in mitochondrial cholesterol transport, including STRL-1, the ortholog of mammalian StAR/STARD1, and a TSPO ortholog^60^. However, the role of steroids in *C. elegans* mitochondria remains unknown. In mammals, a recent study has linked changes in mitochondrial cholesterol transport to changes in cristae structure, mtDNA replication, and complex V activity^61^. Our findings extend this work by showing that CD also alters TCA-cycle metabolism (Fig. 6H–J). This metabolic remodeling may reflect impaired ETC function, because TCA-cycle flux depends on ETC-mediated regeneration of NAD⁺, and our transcriptomic signature resembles that reported following ETC disruption. If conserved in mammals, this link could provide a framework for investigating the consequences of low cholesterol availability or impaired mitochondrial cholesterol transport in disorders such as Smith–Lemli–Opitz syndrome^62^. These findings may also be relevant to Alzheimer’s disease (AD), in which altered brain cholesterol homeostasis and mitochondrial dysfunction have both been reported, although the relationship between them remains unclear^63^. Our findings provide a testable hypothesis for how altered cholesterol availability could influence mitochondrial function in AD.

## RESOURCE AVAILABILITY

### Lead contact

Further information and requests for resources and reagents should be directed to the lead contact, Amir Sapir.

### Materials availability

Reagents generated in this study are available from the Lead Contact upon request.

### Data and code availability

The RNA-seq, lipidomic, and metabolomic datasets generated in this study have been deposited in Zenodo and are publicly available under the following DOIs:

RNA-seq (https://doi.org/10.5281/zenodo.23860035),

Lipidomics (https://doi.org/10.5281/zenodo.23861089),

Metabolomics (https://doi.org/10.5281/zenodo.23860774).

Custom Fiji (ImageJ) macros and R scripts used in this study are available from the corresponding author upon reasonable request.

## ACKNOWLEDGMENTS

We thank Benjamin Podbilewicz (Department of Biology, Technion – Israel Institute of Technology, Haifa, Israel), Shane Rea (Department of Laboratory Medicine and Pathology, University of Washington, Seattle, WA, USA), Paul W. Sternberg (Division of Biology and Biological Engineering, California Institute of Technology, Pasadena, CA, USA), Einav Gross (The Faculty of Medicine, The Hebrew University of Jerusalem, Israel), and Aleksandra Trifunovic (Institute for Mitochondrial Diseases and Ageing, University of Cologne, Germany) for providing *Caenorhabditis elegans* strains. We thank Yehonatan Sharaby (Oranim College of Education, Kiryat Tivon, Israel) for statistical consulting and Oz Solomon (Multiomic center, Technion – Israel Institute of Technology, Haifa, Israel) for bioinformatics assistance. Some strains were provided by the Caenorhabditis Genetics Center (CGC), which is funded by the NIH Office of Research Infrastructure Programs (P40 OD010440). This work was supported by the Israel Science Foundation (ISF) grant number 779/21 to Amir Sapir.

## AUTHOR CONTRIBUTIONS

O.B.H., B.T., Y.G., and A.S. designed the research. R.S. and H.J.K. devised the synthesis of the sterols and provided the sterol library. O.B.H., B.T., R.R., H.Z., I.A., B.A., Y.G., L.S., B.S., and A.S. performed the experiments. H.Z. and M.L. performed the RNA-seq and prepared the data for DESeq2 analysis. O.B.H., A.S., B.A., and I.A. performed the metabolomic and lipidomic experiments; O.B.H., A.S., L.S., and B.S. performed the imaging experiments. O.B.H. performed the bioinformatic analysis. O.B.H., B.T., M.L., Y.G., and A.S. analyzed the data. O.B.H. and A.S. prepared the figures and wrote the paper.

## SUPPLEMENTAL INFORMATION

Document S1. Supplemental Information and Figures S1–S2.

Table S1.

DataSets 1-3.

## STAR*METHODS

*C. elegans* strains and culture conditions

All solutions were prepared using HPLC-grade double-distilled water (Cat# 002321060200, Biolabs-Biology). M9 salt solution, which serves as the basis of minimal essential medium (MEM), was prepared according to a previously published protocol^18^. Briefly, 42 mM Na₂HPO₄, 22 mM KH₂PO₄, 86 mM NaCl, and 19 mM NH₄Cl were dissolved and supplemented with 1 mM MgSO₄ and 0.1 mM CaCl₂. The pH was adjusted to 7.2 using NaOH or KOH prior to sterilization by autoclaving for 20 minutes (min). Solutions were stored at room temperature until use. M9-based minimal medium was prepared by diluting M9 salts five times in water and supplementing with glucose (0.4% w/v), MgSO₄ (1 mM), and CaCl₂ (0.1 mM). Media were prepared under sterile conditions and used as specified in the experimental procedures.

*Escherichia coli* strain NA22 was cultured in MEM for 24 h at 37 °C with shaking. Cultures were harvested, and bacterial pellets were resuspended in S. basal buffer to a final OD₆₀₀ of 60. Bacteria were supplied to all experimental cultures at the beginning of the experiment (L1 larvae) at a final OD₆₀₀ of 1.5. *C. elegans* strains were cultured in liquid medium according to a previously described protocol^18^. Animals were grown at 20 °C and maintained in S. complete medium. Synchronized L1 larvae were obtained by bleaching and incubating the eggs for 24 h in S. basal without food. Experiments were performed in S. complete with *E. coli* NA22, supplemented with 13 µM cholesterol (cholesterol-supplemented) or with EtOH only (cholesterol-depleted). Synchronized larvae were grown for approximately 3 days, until most *C. elegans* reached adulthood. Cultures were continuously shaken, and animal density did not exceed three *C. elegans* per 5 µL of culture medium. Strains that did not grow well in liquid culture were grown on OP50-seeded plates.

All *C. elegans* strains used in this study, including their genotypes and experimental applications, are listed in Table 1.

**Table 1.**
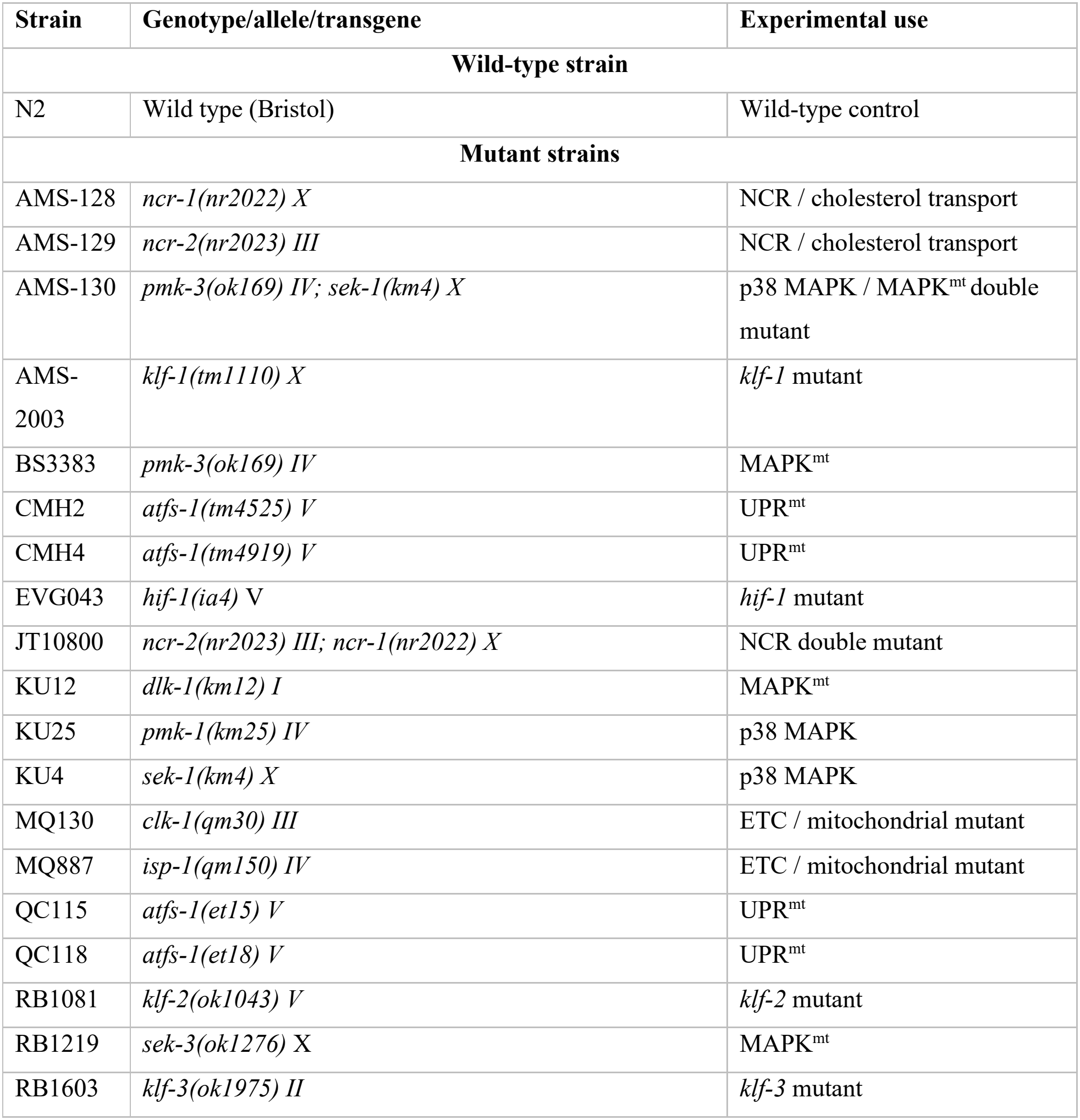
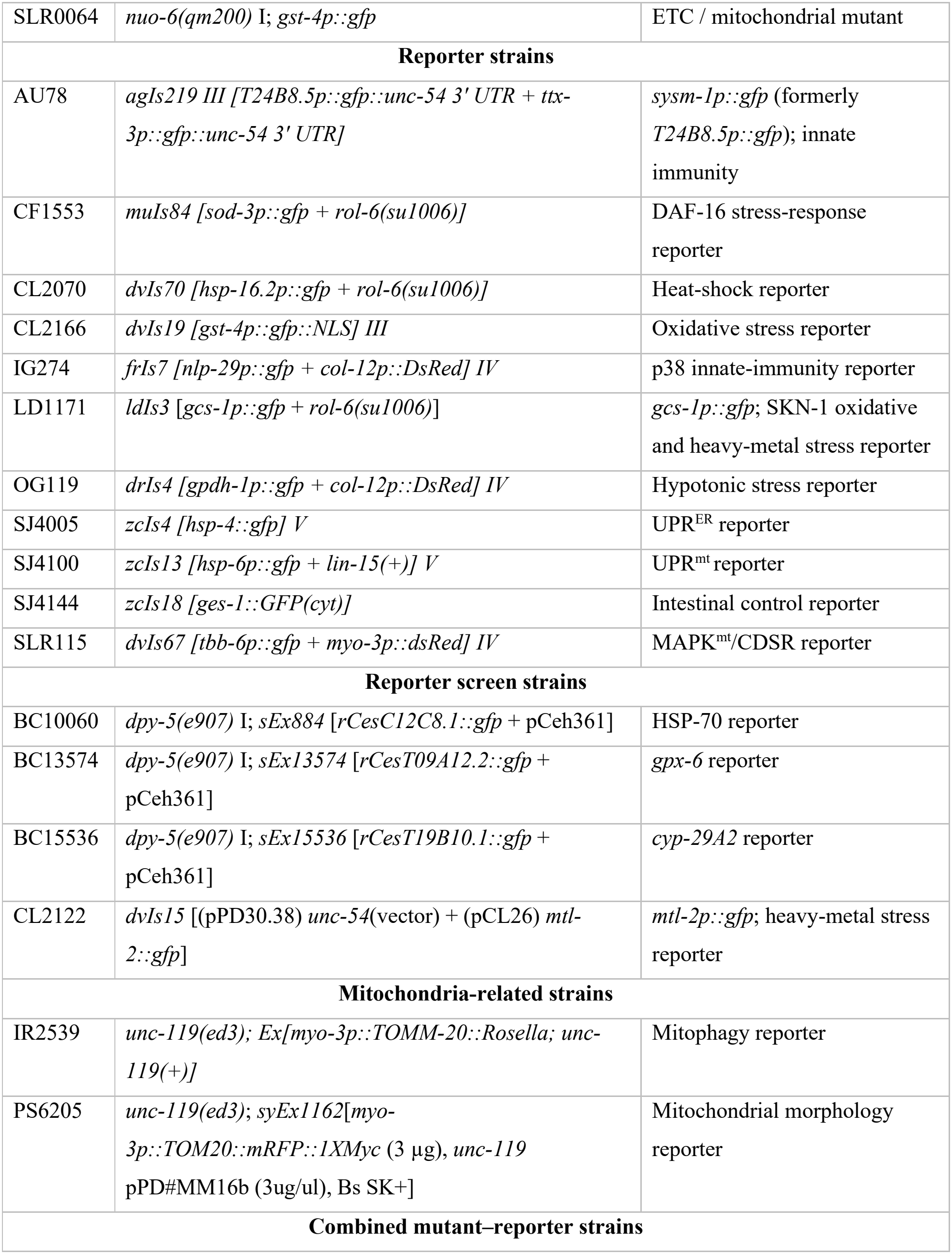
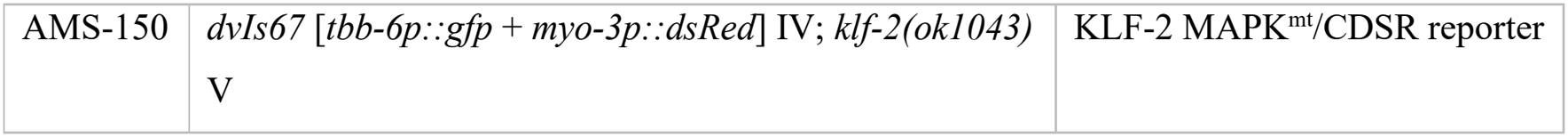
*C. elegans* strains used in this study.

| **Strain** | **Genotype/allele/transgene** | **Experimental use** |
|---|---|---|
| **Wild-type strain** |  |  |
| N2 | Wild type (Bristol) | Wild-type control |
| **Mutant strains** |  |  |
| AMS-128 | *ncr-1(nr2022) X* | NCR / cholesterol transport |
| AMS-129 | *ncr-2(nr2023) III* | NCR / cholesterol transport |
| AMS-130 | *pmk-3(ok169) IV; sek-1(km4) X* | p38 MAPK / MAPK<sup>mt</sup> double mutant |
| AMS-2003 | *klf-1(tm1110) X* | *klf-1* mutant |
| BS3383 | *pmk-3(ok169) IV* | MAPK<sup>mt</sup> |
| CMH2 | *atfs-1(tm4525) V* | UPR<sup>mt</sup> |
| CMH4 | *atfs-1(tm4919) V* | UPR<sup>mt</sup> |
| EVG043 | *hif-1(ia4)* V | *hif-1* mutant |
| JT10800 | *ncr-2(nr2023) III; ncr-1(nr2022) X* | NCR double mutant |
| KU12 | *dlk-1(km12) I* | MAPK<sup>mt</sup> |
| KU25 | *pmk-1(km25) IV* | p38 MAPK |
| KU4 | *sek-1(km4) X* | p38 MAPK |
| MQ130 | *clk-1(qm30) III* | ETC / mitochondrial mutant |
| MQ887 | *isp-1(qm150) IV* | ETC / mitochondrial mutant |
| QC115 | *atfs-1(et15) V* | UPR<sup>mt</sup> |
| QC118 | *atfs-1(et18) V* | UPR<sup>mt</sup> |
| RB1081 | *klf-2(ok1043) V* | *klf-2* mutant |
| RB1219 | *sek-3(ok1276)* X | MAPK<sup>mt</sup> |
| RB1603 | *klf-3(ok1975) II* | *klf-3* mutant |
| SLR0064 | *nuo-6(qm200)* I; *gst-4p::gfp* | ETC / mitochondrial mutant |
| **Reporter strains** |  |  |
| AU78 | *agIs219 III [T24B8.5p::gfp::unc-54 3' UTR + ttx-3p::gfp::unc-54 3' UTR]* | *sysm-1p::gfp* (formerly *T24B8.5p::gfp*); innate immunity |
| CF1553 | *muIs84 [sod-3p::gfp + rol-6(su1006)]* | DAF-16 stress-response reporter |
| CL2070 | *dvIs70 [hsp-16.2p::gfp + rol-6(su1006)]* | Heat-shock reporter |
| CL2166 | *dvIs19 [gst-4p::gfp::NLS] III* | Oxidative stress reporter |
| IG274 | *frIs7 [nlp-29p::gfp + col-12p::DsRed] IV* | p38 innate-immunity reporter |
| LD1171 | *ldIs3* [*gcs-1p::gfp* + *rol-6(su1006)*] | *gcs-1p::gfp*; SKN-1 oxidative and heavy-metal stress reporter |
| OG119 | *drIs4 [gpdh-1p::gfp + col-12p::DsRed] IV* | Hypotonic stress reporter |
| SJ4005 | *zcIs4 [hsp-4::gfp] V* | UPR<sup>ER</sup> reporter |
| SJ4100 | *zcIs13 [hsp-6p::gfp + lin-15(+)] V* | UPR<sup>mt</sup> reporter |
| SJ4144 | *zcIs18 [ges-1::GFP(cyt)]* | Intestinal control reporter |
| SLR115 | *dvIs67 [tbb-6p::gfp + myo-3p::dsRed] IV* | MAPK<sup>mt</sup>/CDSR reporter |
| **Reporter screen strains** |  |  |
| BC10060 | *dpy-5(e907)* I; *sEx884* [*rCesC12C8.1::gfp* + pCeh361] | HSP-70 reporter |
| BC13574 | *dpy-5(e907)* I; *sEx13574* [*rCesT09A12.2::gfp* + pCeh361] | *gpx-6* reporter |
| BC15536 | *dpy-5(e907)* I; *sEx15536* [*rCesT19B10.1::gfp* + pCeh361] | *cyp-29A2* reporter |
| CL2122 | *dvIs15* [(pPD30.38) *unc-54*(vector) + (pCL26) *mtl-2::gfp*] | *mtl-2p::gfp*; heavy-metal stress reporter |
| **Mitochondria-related strains** |  |  |
| IR2539 | *unc-119(ed3); Ex[myo-3p::TOMM-20::Rosella; unc-119(+)]* | Mitophagy reporter |
| PS6205 | *unc-119(ed3)*; *syEx1162*[*myo-3p::TOM20::mRFP::1XMyc* (3 µg), *unc-119* pPD#MM16b (3ug/ul), Bs SK+] | Mitochondrial morphology reporter |
| **Combined mutant–reporter strains** |  |  |
| AMS-150 | *dvIs67* [*tbb-6p::gfp* + *myo-3p::dsRed*] IV; *klf-2(ok1043)* V | KLF-2 MAPK<sup>mt</sup>/CDSR reporter |

### Sterol supplementation

Sterols were added directly to the culture medium and gently mixed by hand in the culture flask. The sterols and metabolites used in this study, including their sources, stock concentrations, and final concentrations, are listed in Table 2. Sterols were dissolved in ethanol (Cat# 05250501, Biolabs-Biology). For strains grown on plates, OP50-seeded plates contained cholesterol at the same final concentration (13 µM). Control groups received EtOH alone, with solvent concentrations matched across all treatments. For the high-cholesterol condition, cholesterol was supplemented at a final concentration of 130 µM.

**Table 2.** Sterols and metabolites used in this study.

| **Sterol/metabolite** | **Source** | **Cat. No.** | **Stock concentration** | **Final concentration** |
|---|---|---|---|---|
| Cholesterol | Sigma-Aldrich | 26732 | 13 mM | 13 µM |
| 7-Dehydrocholesterol | Santa Cruz Biotechnology | sc-214398 | 13 mM | 13 µM |
| 25*S*-Δ<sup>7</sup>-dafachronic acid<sup>64</sup> | Provided by Prof. Hans-Joachim Knölker |  | 1.625 mM; 500 µM working stock | 500 nM |
| 25*S*-Δ<sup>4</sup>-dafachronic acid<sup>64</sup> | Provided by Prof. Hans-Joachim Knölker |  | 6.5 mM; 500 µM working stock | 500 nM |
| Lophanol<sup>65</sup> | Provided by Prof. Hans-Joachim Knölker |  | 13 mM | 13 µM |
| Cholest-4-en-3-one | Provided by Prof. Hans-Joachim Knölker |  | 13 mM | 13 µM |
| Ethanol (EtOH) | Biolabs-Biology | 05250501 | — | Volume matched to the corresponding sterol treatment |

### Sterol quantification by GC-MS

Sterol quantification was performed based on a previously described protocol^18^ with minor modifications. Briefly, 25,000 *C. elegans* were cultured in 50 mL of medium in a 250-mL Erlenmeyer flask until they reached the day-one adult stage. Three independent biological replicates were prepared. The animals were then harvested and washed five times with S. basal. 100 µL H₂O was added to each sample, followed by homogenization using a motorized pestle for 2 min. Subsequently, 500 µL analytical-grade ethanol containing 5 µg of the internal standard campesterol (Avanti Polar Lipids, Cat# 700122) was added. Fifty microliters of freshly prepared 10 N NaOH in H₂O was then added, tubes were sealed with parafilm, and samples were incubated at 70 °C for 1 h, followed by 3 min at 43 °C. Phase extraction was performed by adding 250 µL H₂O and 500 µL hexane (BioLabs, Cat# 08290601). Tubes were sealed, vortexed for 1 min, and centrifuged at 4,000 × g for 5 min. The upper organic phase (∼500 µL) was collected, and extraction was repeated twice. The combined hexane fractions (∼1.5 mL) were washed with 500 µL H₂O and centrifuged as described above. The organic phase was transferred to GC glass vials, dried under nitrogen gas, and derivatized with 50 µL N,O-bis (trimethylsilyl) trifluoroacetamide (BSTFA; Sigma-Aldrich, Cat# 155195) at 80 °C for 30 min. Subsequently, 150 µL hexane was added to each vial. Five microliters of each sample were injected into an Agilent 7890A gas chromatograph (Agilent Technologies) equipped with an Rxi-5Sil MS capillary column (30 m length, 0.25 mm ID, 0.25 µm film thickness; Restek) and coupled to an Agilent 5975C single-quadrupole mass spectrometer. The oven temperature program was as follows: initial temperature 70 °C; ramped at 20 °C/min to 250 °C; then at 10 °C/min to 320 °C; held at 320 °C for 10 min. Injector temperature was set to 280 °C. Helium was used as a carrier gas at a constant flow of 1 mL/min. Splitless injection was used with a purge time of 1 min. The transfer line temperature was set at 320 °C. Mass spectrometry conditions were: electron impact ionization (70 eV), ion source temperature 230 °C, quadrupole temperature 150 °C, and scan range 40–550 m/z. Sterols were identified based on retention time and comparison of fragmentation spectra with commercial standards and reference spectra from the NIST 08 library. Quantification was performed by calculating the ratio of the sterol peak area to the peak area of the internal standard and applying this ratio to the linear regression equation derived from the corresponding calibration curve. Calibration curves were generated using purified commercial sterol standards dissolved in EtOH at concentrations ranging from 3.125 to 50 µg/mL, each containing 5 µg internal standard. Standards were dried, derivatized as described above, and analyzed by GC–MS. Linear regression equations were used to determine sterol concentrations in experimental samples.

### Reporter screen and fluorescence quantification

Stress-reporter strains (Table 1) were exposed to cholesterol-supplemented or cholesterol-depleted conditions from synchronized L1 larvae until adulthood, as described above. For imaging, three biological replicates were performed for each reporter, with *C. elegans* mounted in groups of 10 animals on agar pads in levamisole hydrochloride (MP Biomedicals, Cat# 155228; 1 M stock diluted to 10 mM in S. basal). Images were acquired using an Olympus BX53F2/53/43 microscope equipped with an Olympus DP74 camera and a 10× objective. For each image, an ROI was drawn around each animal, and raw integrated density (IntDen) was measured using Fiji (ImageJ); each animal was treated as one data point. In the *klf-2* experiments, *tbb-6p::gfp* fluorescence was imaged in the same way, but an ROI was drawn around the entire group of 10 animals and the IntDen of each group was used as one biological replicate, in wild-type and *klf-2(ok1043)* backgrounds under cholesterol-supplemented and cholesterol-depleted conditions, using five biological replicates per condition.

### Dietary cholesterol titration across two generations

To examine the dose dependence of the CDSR, synchronized L1 larvae of the *tbb-6p::gfp* reporter strain SLR115 (Table 1) were grown under decreasing dietary cholesterol concentrations in ten-fold serial dilutions. In the first generation, cholesterol was supplemented at concentrations of 13 µM to 0.13 nM; in the second generation, reporter expression was analyzed at 13 µM to 1.3 nM, and development was scored at 130 µM to 1.3 nM. EtOH was used as a vehicle control, with solvent concentrations matched across treatments, and untreated cultures (no EtOH, no sterols) were included as an additional control. First-generation adults were synchronized by bleaching, and their progeny were grown under the same cholesterol concentration to obtain the second generation. *tbb-6p::gfp* fluorescence was imaged and quantified in groups of 10 *C. elegans* in both generations, as described for the stress-reporter strains. In the second generation, approximately 40 *C. elegans* were randomly selected from each replicate after 4 days and scored as adult or non-adult. Three biological replicates were performed for each condition.

### Gene expression analysis by RT-qPCR

For gene expression analyses, a total of 500 adult animals were harvested per sample. Total RNA was extracted using TRIzol reagent (Cat# 1141831, Biolabs-Biology) and purified using the DirectZol RNA kit (Cat# R2072, Zymo Research), including on-column DNase treatment. RNA concentration was quantified using a Qubit 3.0 Fluorometer (Thermo Fisher Scientific), and 1 µg of total RNA was used for cDNA synthesis using the qScript cDNA Synthesis Kit (Cat# 95047-100, QuantaBIO). RT-qPCR was performed using PowerTrack SYBR Green Master Mix (Cat# A46109, Applied Biosystems) on a QuantStudio 1 Real-Time PCR System (Thermo Fisher Scientific). Each 10 µL reaction contained 0.2 µM of each primer and 4 ng cDNA. Cycling conditions were 95 °C for 20 s, followed by 40 cycles of 95 °C for 1 s and 60 °C for 20 s, followed by melt-curve analysis. Primer efficiencies were determined using fivefold serial dilutions and accepted between 95% and 115%. Gene expression was normalized to *pmp-3* following^66^ and calculated using the 2^−ΔΔCt^ method. No-template controls were included in all runs. Technical replicates that did not meet the quality-control criteria were excluded from the final analysis. Primers were designed using NCBI Primer-BLAST and synthesized by Integrated DNA Technologies (IDT); primer sequences are listed in Table 3.

**Table 3.**
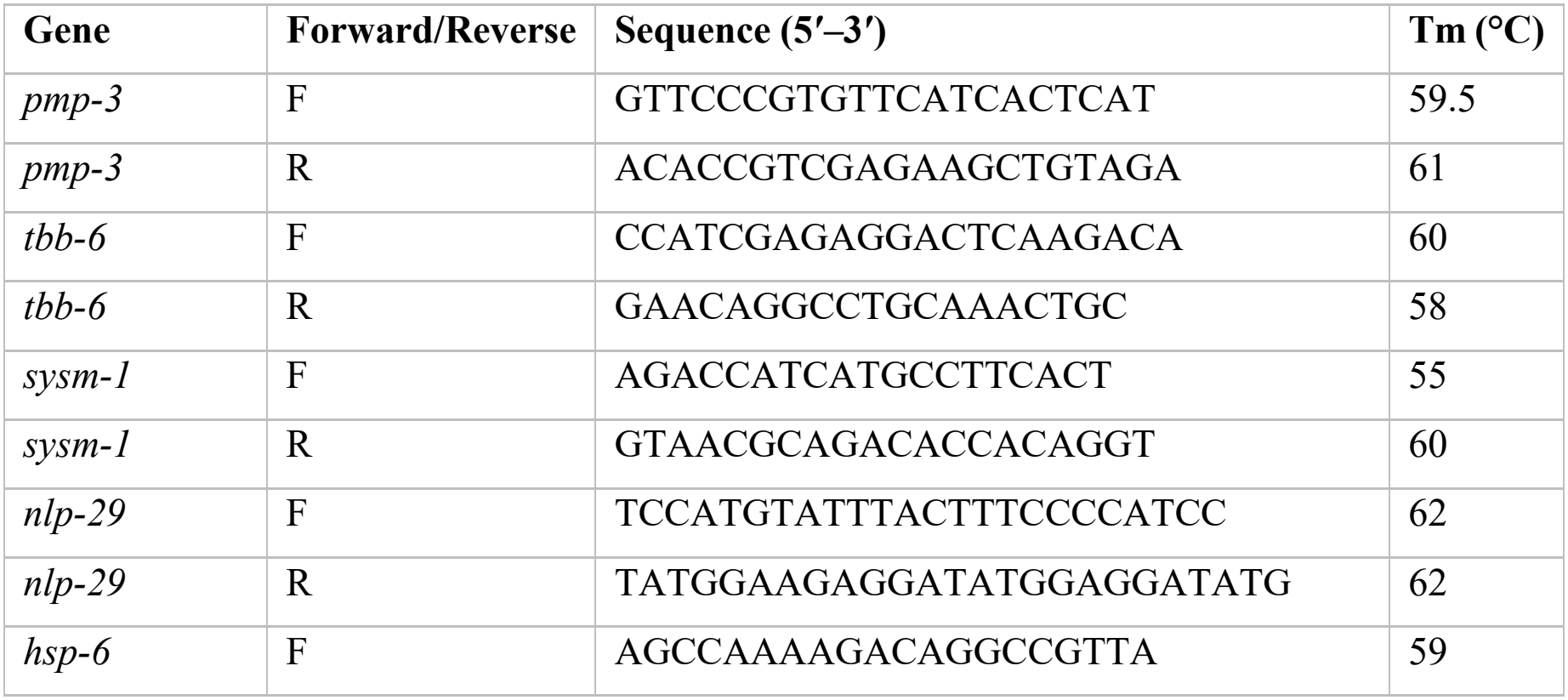
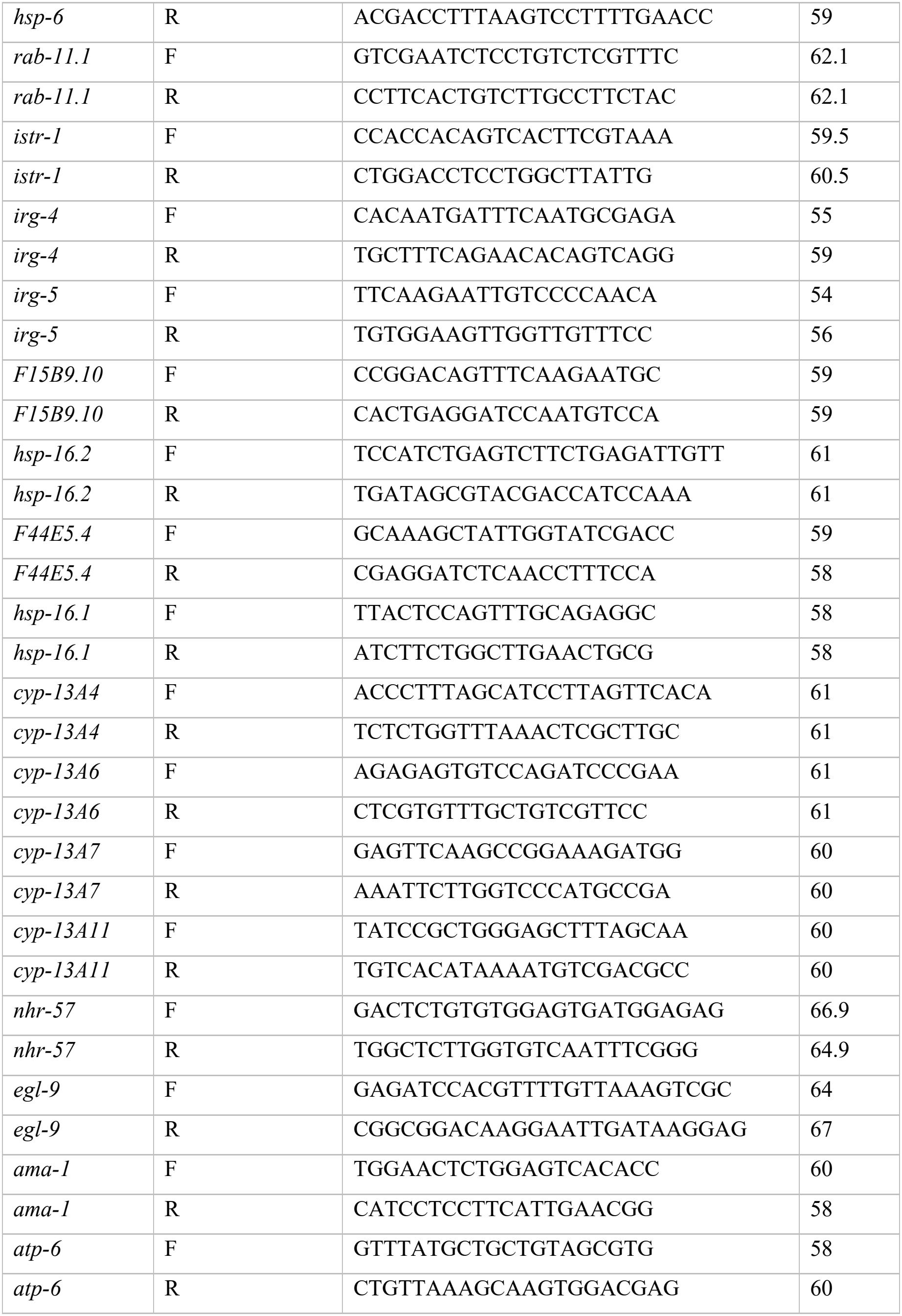
Primers used in this study for qPCR.

### RNA sequencing (RNA-seq) and bioinformatic analysis

#### RNA-seq processing and differential expression

RNA-seq analysis was performed on four biological replicates per condition. RNA was extracted using TRIzol reagent followed by purification with the DirectZol RNA kit. RNA concentration was determined using the Qubit RNA Broad Range (BR) Assay Kit (Thermo Fisher Scientific), and RNA integrity (RIN) was evaluated using the Agilent 4150 TapeStation System with the RNA ScreenTape assay. Library preparation and sequencing were performed at the Genomics Unit, Institute of Evolution, University of Haifa. For library construction, 1,500 ng of total RNA in a 50 µL volume was subjected to mRNA enrichment using the NEBNext Poly(A) mRNA Magnetic Isolation Module (New England Biolabs), followed by an in-house 3′ mRNA library preparation protocol as previously described^67^. The resulting libraries were quantified using the Qubit dsDNA High Sensitivity (HS) Assay Kit (Thermo Fisher Scientific) and size-profiled using the Agilent 4150 TapeStation with the High Sensitivity D1000 Screen Tape assay. Libraries were pooled and sequenced on an Illumina NovaSeq X Plus platform using paired-end 2 × 150 bp sequencing. Paired-end reads were quality assessed using FastQC v0.12.1 and MultiQC v1.25, trimmed using cutadapt v2.6, aligned to the *C. elegans* reference genome (WBcel235) using STAR v2.7.11b, and quantified using featureCounts 2.1.1.

Differential expression analysis was performed using DESeq2 in R. Genes with ≥10 counts in at least four samples were retained. Cholesterol-supplemented samples were used as the reference condition. Differentially expressed genes (DEGs) were defined as genes with a Benjamini–Hochberg adjusted *P* < 0.05, with no fold-change cutoff; this set (2,003 genes; 1,866 upregulated and 137 downregulated) was used for all DEG counts and for the WormExp analysis. For downstream enrichment analyses, additional fold-change filters were applied to focus on the most strongly changed genes: |log2 fold change| ≥ 1.5 for Gene Ontology enrichment and |log2 fold change| ≥ 2 for tissue enrichment analysis.

### PCA and volcano plot analysis

Variance-stabilizing transformation (VST) was applied to the RNA-seq count data for PCA visualization. PCA and volcano plots were generated in R using DESeq2, ggplot2, and ggrepel. For the volcano plot, log2 fold change represents expression in cholesterol-depleted animals relative to cholesterol-supplemented controls.

### Tissue-enrichment analysis

Tissue-enrichment analysis was performed using WormBase enrichment results for genes with adjusted *P* < 0.05 and |log2 fold change| ≥ 2. Gene ratio was calculated as the number of observed genes divided by the expected number of genes for each tissue or cell type. Related tissue terms were grouped for visualization in R.

### Gene Ontology enrichment analysis

Gene Ontology Biological Process (BP) and Molecular Function (MF) enrichment analyses were performed in R using clusterProfiler and org.Ce.eg.db. Both upregulated and downregulated genes with adjusted *P* < 0.05 and |log2 fold change| ≥ 1.5 were included, using all genes detected in the RNA-seq dataset as the background gene set. Benjamini–Hochberg correction was applied for multiple testing. Redundant GO terms were simplified based on semantic similarity using the Wang method. Enrichment results were visualized in R using ggplot2.

### Steroid-metabolism heatmap

For the steroid-metabolism heatmap, genes overlapping between the RNA-seq dataset and the curated steroid-metabolism atlas gene list (Table 1) were selected. VST-transformed expression values were centered relative to the mean expression of each gene. Hierarchical clustering of genes and samples was performed in R using pheatmap. *lipl-5* was excluded prior to clustering.

### Functional-group enrichment analysis

Functional-group enrichment was analyzed separately for the steroid-metabolism Atlas curated in our laboratory and the MitoCarta3.0 gene sets. *C. elegans* orthologs of MitoCarta3.0 genes were assigned using the atlas. For each functional group, the proportion of significantly differentially expressed genes was calculated relative to the total number of genes in that group and compared with the whole-transcriptome background using Fisher’s exact test, followed by Benjamini–Hochberg correction. For the MitoCarta analysis, genes with adjusted *P* < 0.05 were considered significant and were separated according to the direction of expression change. Metabolism-related MitoCarta pathways were further divided into functional subgroups.

### WormExp enrichment analysis

Genes differentially expressed between cholesterol-supplemented and cholesterol-depleted conditions (adjusted *P* < 0.05) were analyzed using WormExp. The complete list of 2,003 significant genes was used as input for mutant enrichment analysis. Enrichment results were exported and further analyzed in R. The enrichment ratio was calculated as (Counts/ListSize)/(PopHit/Pop Size). FDR values were transformed to −log10(FDR), with values of zero replaced by 1 × 10⁻³²⁰ before transformation. The first 25 terms from the WormExp output were visualized using ggplot2, with −log10(FDR) on the x-axis and bubble size representing the enrichment ratio.

### RNA interference (RNAi) experiments

RNAi feeding experiments were performed using HT115 bacteria, as previously described^68^.

### Functional mutant screen and developmental analysis

Synchronized L1 larvae of the indicated mutant strains were grown under cholesterol-supplemented or cholesterol-depleted conditions. Each condition was initiated with approximately 120 synchronized L1 larvae. The primary screen was performed once, and selected candidates were validated in three biological replicates. In each replicate, approximately 40 *C. elegans* were randomly selected and scored after 4 days as adult or non-adult. Development of wild-type (N2) and HIF-1 mutant (EVG043) *C. elegans* was assessed under the same dietary conditions using five biological replicates per condition. The percentage of *C. elegans* reaching adulthood was calculated for each biological replicate. Representative bright-field images were acquired to document developmental phenotypes.

### Steroid metabolite rescue experiments

Sterol metabolite rescue experiments were performed using five biological replicates per condition. Each replicate was started with approximately 120 synchronized L1 larvae, which were exposed to the indicated sterol metabolites until adulthood. 7-Dehydrocholesterol, lophanol, and cholest-4-en-3-one were used at a final concentration of 13 µM, whereas 25*S*-Δ^7^-dafachronic acid and 25*S*-Δ^4^-dafachronic acid were used at 500 nM. EtOH was used as a vehicle control, with solvent concentrations matched across treatments. For the *tbb-6p::gfp* reporter, 10 adult animals were selected for imaging. An ROI was drawn around the entire group of 10 *C. elegans*, and raw integrated density (IntDen) was measured using Fiji (ImageJ). The IntDen value obtained for each group of 10 *C. elegans* was used as one biological replicate for statistical analysis. For the *klf-2* rescue experiment, Developmental progression was assessed after 4 days. Three biological replicates were performed for each condition, with approximately 40 *C. elegans* randomly selected from each replicate and scored as adult or non-adult. The percentage of *C. elegans* reaching adulthood was calculated for each replicate.

### Mitochondrial DNA quantification by qPCR

Relative mitochondrial DNA (mtDNA) content was quantified by qPCR as previously described^69^. Synchronized L1 larvae were exposed to cholesterol-supplemented or cholesterol-depleted conditions and collected at the L4 and adult stages. For each biological replicate, five *C. elegans* were transferred into PCR tubes containing 25 µL *C. elegans* lysis buffer supplemented with proteinase K (1.25 mg/mL) and stored at −80 °C. Samples were incubated at 65 °C for 1 h followed by incubation at 95 °C for 15 min, after which 70 µL H₂O was added. One microliter of each lysate was used as a template for qPCR. The mitochondrial gene *atp-6* and the nuclear gene *ama-1* were amplified to quantify mitochondrial and nuclear DNA, respectively. Relative mtDNA content was calculated from ΔCt (Ct *atp-6* − Ct *ama-1*). Five biological replicates were analyzed for each condition and developmental stage. Primer sequences for *atp-6* and *ama-1* are listed in Table 3.

### Mitochondrial morphology analysis

Mitochondrial morphology was analyzed using Fiji (ImageJ), based on a previously described method^69^. Adult PS6205 *C. elegans* (*myo-3p::TOM20::mRFP*) were imaged using a Nikon Ti2 spinning-disk confocal microscope with a 60× oil-immersion objective, focusing on body-wall muscle in the posterior region. Z-stacks were acquired using 561 nm excitation, and the clearest Z-slice was manually selected for each *C. elegans*. Images were segmented and skeletonized using a custom Fiji macro to quantify mitochondrial number, area, branch length, junctions, endpoints, and aspect ratio. Macro-generated values were used for statistical analysis without further modification.

### Mitophagy analysis using Rosella

Mitophagy was measured in adult IR2539 *C. elegans* expressing the *myo-3p::TOMM-20::Rosella* reporter, based on a previously described method^69^. Adult *C. elegans* were imaged using a Nikon Ti2 spinning-disk confocal microscope with a 20× objective, and the ROI was manually selected in the head region. DsRed and GFP^sep^ fluorescence were quantified using a custom Fiji (ImageJ) macro, with background calculated from two regions and subtracted from each channel. The background-corrected GFP^sep^/DsRed ratio was used for statistical analysis without further modification.

### Antioxidant treatments

SLR115 (*tbb-6p::gfp*) *C. elegans* were treated with vitamin C (5 mM; L-ascorbic acid; Cayman Chemical, Cat# 14656) or Mito-TEMPO (500 µM; MedChemExpress, Cat# HY-112879) in 24-well plates. Mito-TEMPO was dissolved in double-distilled water to a 50 mM stock solution, and vitamin C was prepared as a 200 mM stock solution by diluting a 1 M solution 1:5 in double-distilled water; stocks were aliquoted (vitamin C in light-protected tubes) and stored at −20 °C. Each well contained 900 µL of S. complete medium with food and approximately 120 synchronized L1 larvae, to which 100 µL of treatment solution, diluted in water to reach the indicated final concentration, was added (final volume, 1 mL). Water was used as a vehicle control, with volumes matched across treatments. *C. elegans* were exposed until adulthood, and fluorescence intensity was measured as described above.

### Thin-Layer Chromatography (TLC)

For qualitative TLC analysis, total lipids were extracted from *C. elegans* based on a previously described protocol^70^, with minor modifications. Briefly, 300 mg of lyophilized *C. elegans* pellets were resuspended in 375 µL ddH₂O, 750 µL chloroform, and 1,500 µL methanol in 15 mL tubes. Samples were vortexed at low speed for 20 min at room temperature. Subsequently, 750 µL chloroform and 750 µL 0.2 N HCl were added, followed by vortexing at low speed for 20 min. An additional 375 µL ddH₂O and 1,500 µL methanol were then added, and samples were centrifuged at 1,000 × g for 5 min to separate the phases. The lower organic phase was collected and mixed with a pre-equilibrated aqueous wash solution containing 600 µL ddH₂O, 750 µL 0.2 N HCl, 1,500 µL chloroform, and 1,500 µL methanol. Samples were vortexed for 30 s and centrifuged at 1,000 × g for 5 min. The lower chloroform phase was transferred to 4 mL glass vials, dried under nitrogen gas, and stored at −20 °C until further analysis. Dried lipid extracts were resuspended in 100 µL chloroform and analyzed by thin-layer chromatography (TLC) using Silica gel 60 F₂₅₄ plates (Supelco). Prior to sample loading, plates were pre-washed with solvent system A (chloroform:methanol:water, 60:30:5, v/v/v) and dried. Lipid standards (2 µL) and extracted lipid samples (∼20 µL) were spotted onto the plates. Lipid separation was performed using two sequential solvent systems. Plates were first developed to approximately half their height using solvent system A and dried, followed by development to full length using solvent system B (n-hexane: diethyl ether: acetic acid, 80:20:1.5, v/v/v). For lipid visualization, plates were uniformly sprayed with 20% (v/v) sulfuric acid and heated to 150–200 °C until lipid bands became visible. Plates were documented using a flatbed scanner and high-resolution digital imaging. Lipid bands were assessed qualitatively by comparison with the spotted standards; no densitometric quantification was performed.

### Lipidomic profiling

For LC–MS lipidomic profiling, adult *C. elegans* grown under cholesterol-supplemented and cholesterol-depleted conditions were collected and stored at −80 °C until analysis. Four biological replicates, containing 5000 *C. elegans* per replicate, were analyzed for each condition. Prior to storage, *C. elegans* were washed seven times in S. basal to clean them as much as possible of the bacterial feed. Lipids were extracted using 300 µL of ice-cold butanol: methanol (1:1, v/v). Samples were homogenized with CK14 ceramic beads using a Precellys homogenizer (Bertin Technologies) at 6000 rpm for three cycles of 30 s with 30-s pauses between cycles at 4 °C, followed by centrifugation at 18000 rpm for 15 min at 4 °C. Lipidomic analysis was performed using a Vanquish Flex HPLC system coupled to an Orbitrap Exploris 240 mass spectrometer (Thermo Fisher Scientific), using an Acclaim C30 column (100 × 2.1 mm, 3.0 µm) maintained at 60 °C. Mobile phase A consisted of acetonitrile: water (60:40) containing 10 mM ammonium formate and 0.1% formic acid, and mobile phase B consisted of isopropanol: acetonitrile (90:10) containing 10 mM ammonium formate and 0.1% formic acid. Samples were analyzed separately in positive and negative ionization modes over an *m/z* range of 120–1700. Lipid species were identified using Compound Discoverer 3.5. Lipid identifications were assigned grades A, B, or C, and only grade A (Level A) identifications were included in the statistical analysis.

Data were normalized using probabilistic quotient normalization (PQN) and then normalized to the number of animals. Statistical analyses were performed using limma on log2-transformed values for the comparison of cholesterol versus EtOH, with FDR correction for multiple comparisons. Statistical significance was defined as FDR < 0.05. For the volcano plot, differentially abundant lipids were defined by FDR < 0.05 and |log2 fold change| > 1.

### Metabolomic profiling

Adult *C. elegans* grown under cholesterol-supplemented and cholesterol-depleted conditions were collected and stored at −80 °C until analysis. Four biological replicates, containing 5000 *C. elegans* per replicate, were analyzed for each condition. Prior to storage, *C. elegans* were washed seven times in S. basal to clean them as much as possible of the bacterial feed. Metabolites were extracted using 300 µl of ice-cold methanol:acetonitrile:water (5:3:2, v/v/v). An internal standard mixture containing ¹³C₆-glucose, ¹³C₅-glutamine, ¹³C₃-pyruvate, ¹³C₃-lactate, and ¹³C₅-glutamate was added before extraction. Samples were homogenized with CK14 ceramic beads using a Precellys homogenizer (Bertin Technologies) at 6000 rpm for three cycles of 30 s with 30-s pauses between cycles at 4 °C, followed by centrifugation at 18000 rpm for 15 min at 4 °C. Metabolomic analysis was performed using a Vanquish Flex HPLC system coupled to an Orbitrap Exploris 240 mass spectrometer (Thermo Fisher Scientific), using a ZIC-pHILIC column (150 × 2.1 mm, 5 µm) maintained at 45 °C. Mobile phases consisted of 20 mM ammonium carbonate adjusted to pH 9.2 with 0.1% ammonium hydroxide and acetonitrile, at a flow rate of 0.2 mL/min. Samples were analyzed in polarity-switching mode over an *m/z* range of 67–1000. Metabolites were identified and quantified using Compound Discoverer 3.5 (Thermo Fisher Scientific), based on accurate mass and retention-time matching against an in-house standards library and MS/MS spectral matching against an in-house mzVault library, using a mass tolerance of 5 ppm and a retention-time tolerance of 0.5 min. Only metabolites with Level A identification (matching both accurate mass and retention time in the in-house standards library and MS/MS spectra in the mzVault library) were included in the statistical analysis. Data were normalized using probabilistic quotient normalization (PQN) and then adjusted for the number of animals. Statistical analyses were performed using limma on log2-transformed values for the comparison of cholesterol versus EtOH, with FDR correction for multiple comparisons. Statistical significance was defined as FDR < 0.05. Changes in TCA-cycle metabolite abundance were mapped onto a schematic representation of the TCA cycle and mitochondrial electron transport chain, based on the metabolomic profiling results.

### Statistical analysis and data visualization

Statistical analyses were performed using GraphPad Prism or R. Normality was assessed using GraphPad Prism. Normally distributed two-group comparisons were analyzed using an unpaired two-tailed Student’s *t*-test or Welch’s *t*-test when variances were unequal, whereas non-normally distributed data were analyzed using the Mann–Whitney test. Multiple-group analyses were performed using ANOVA or Kruskal–Wallis tests with the indicated multiple-comparison procedures, as appropriate. RNA-seq and enrichment analyses and visualization were performed using DESeq2, clusterProfiler, ggplot2, ggrepel, and pheatmap. Figures were assembled in Adobe Photoshop (Adobe Systems).

