## Supplementary data for "Cholesterol deficiency in *C. elegans* activates MAPK^mt^ signaling to preserve mitochondrial homeostasis"

### SUPPLEMENTAL DATA

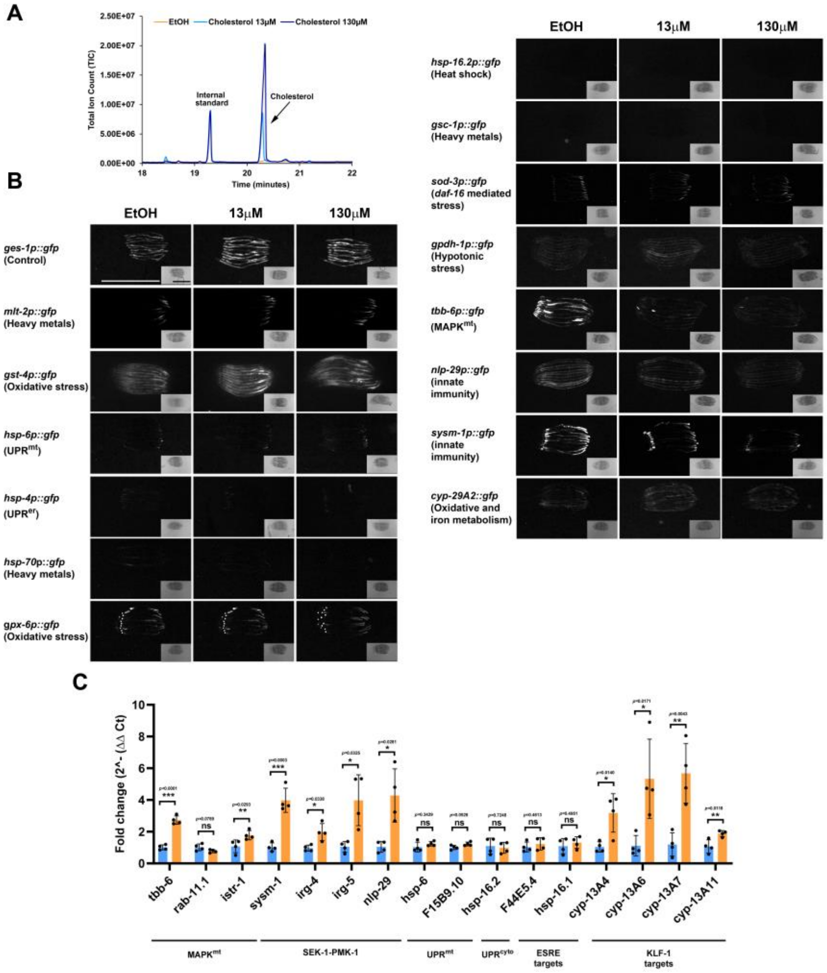


**Figure S1 | Cholesterol availability selectively regulates cellular stress responses in *C. elegans***.

**A.** Representative GC–MS chromatograms of sterols extracted from animals grown under cholesterol-depleted (EtOH), cholesterol-supplemented (13 µM), or high-cholesterol (130 µM) conditions; campesterol was used as the internal standard. **B.** Representative fluorescence images of stress-response reporters under the indicated cholesterol conditions. Insets show corresponding bright-field images. Scale bar, 1 mm. **C.** RT-qPCR analysis of stress-related genes in animals grown under cholesterol-depleted or cholesterol-supplemented conditions; n = 4 biological replicates. Expression is shown relative to the cholesterol-supplemented control. Statistical significance was determined using Student’s *t*-test, Welch’s *t*-test (unequal variances), or the Mann–Whitney test (*hsp-6*), as appropriate. Exact *p*-values are shown; ns, not significant.

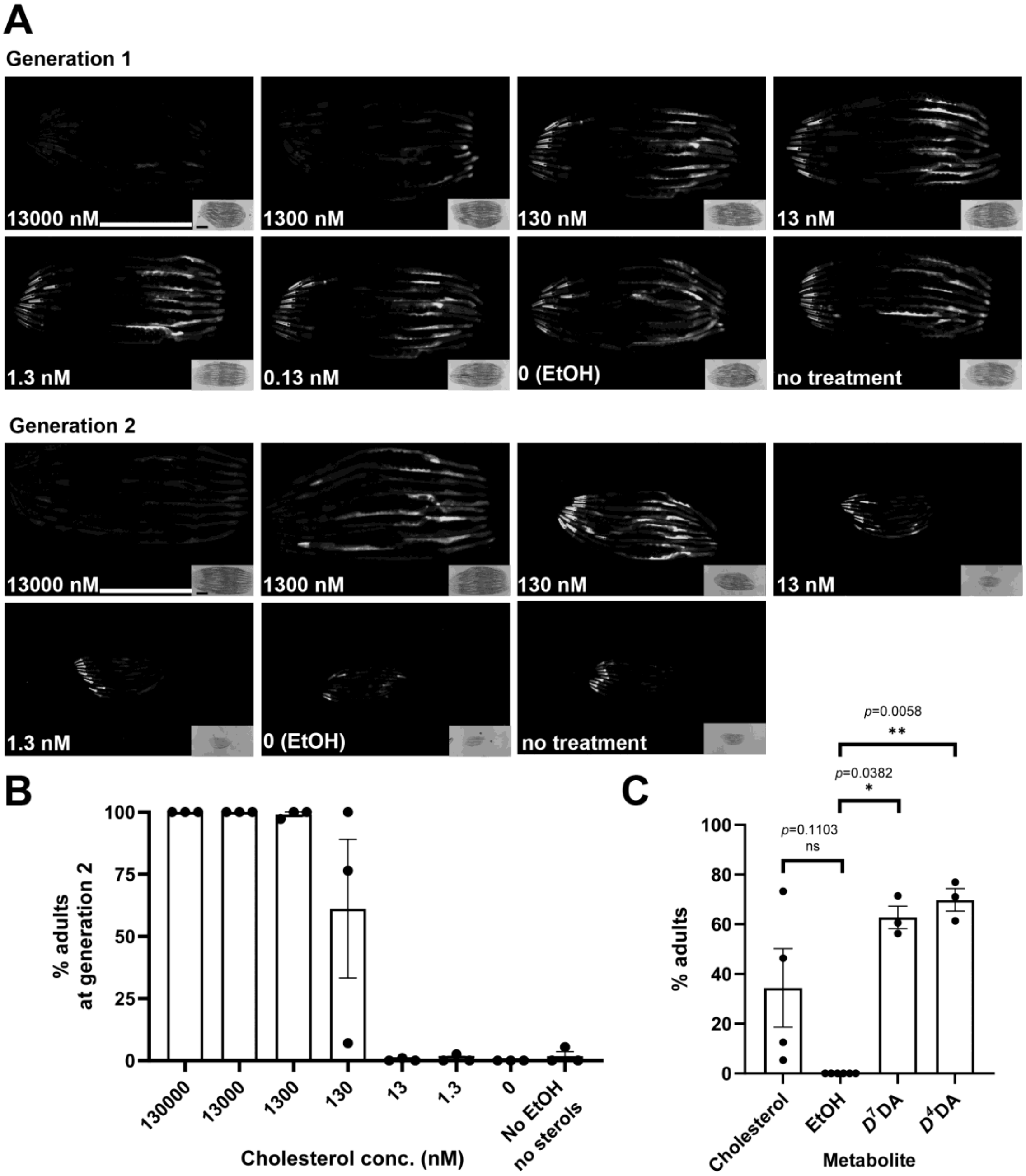


**Figure S2 | The cholesterol deficiency stress response precedes developmental defects in *C. elegans.***

**A.** Representative fluorescence images of *tbb-6p::gfp* expression in animals grown under decreasing dietary cholesterol concentrations across two consecutive generations. Insets show corresponding bright-field images. Scale bar, 0.5 mm. **B.** Percentage of animals reaching adulthood in the second generation under the indicated cholesterol concentrations. Bars represent mean ± SEM, with individual biological replicates shown as dots (n = 3). Cholesterol depletion induced *tbb-6p::gfp* expression before the onset of developmental defects. **C.** Percentage of *ncr-1; ncr-2* double-mutant animals that reached adulthood in the first generation under the indicated steroid-supplementation conditions. Statistical significance was assessed using the Kruskal–Wallis test followed by Dunn’s multiple-comparisons test, comparing each condition with the EtOH vehicle control.

**Table S1.** Sterol-metabolism Atlas: a manually curated library of 150 *C. elegans* genes with sequence similarity to human genes of sterol metabolism.
